# Lack of Tumor Growth Inhibition by Ivermectin in Preclinical Human Cancer Models

**DOI:** 10.64898/2026.12.15.773906

**Authors:** Sergio Alcoser, Lawrence Anderson, Rosemarie Aurigemma, Nathan P. Coussens, Zahra Davoudi, Thomas S. Dexheimer, Daniel P. Fitzgerald, Omar Lopez, Christophe Marchand, Thomas Silvers, Melanie A. Simpson, Beverly A. Teicher, James H. Doroshow

**Affiliations:** Developmental Therapeutics Program, National Cancer Institute at Frederick, Frederick, MD, USA; Applied and Developmental Research Directorate, Frederick National Laboratory for Cancer Research (FNLCR), Frederick, MD, USA; Division of Cancer Treatment and Diagnosis (DCTD), National Cancer Institute, Bethesda, MD, USA

**Keywords:** oncology, preclinical models, xenografts, NCI-60, parasitic drugs, ivermectin pharmacokinetics

## Abstract

**Purpose:** Based on reports of the antiparasitic drug ivermectin being repurposed to treat patients with cancer, we assessed the drug’s ability to inhibit the growth of human and mouse tumor cell lines in appropriate *in vitro* and *in vivo* models at clinically achievable concentrations and in combination with the antiparasitic drugs fenbendazole and mebendazole.

**Methods:** Ivermectin concentrations spanning the safe and clinically effective, FDA-approved dose were evaluated in the NCI-60 high-throughput panel of 60 cell lines derived from 9 cancer types and a panel of 32 patient-derived colorectal organoids, the former also evaluating combinations of ivermectin with fenbendazole and mebendazole. For *in vivo* studies, ivermectin was administered at the maximum tolerated dose of 7.5 mg/kg once daily for 5 days (by oral and intraperitoneal routes) over two or more cycles to mouse syngeneic (4T1 breast, B16-F10 melanoma, Lewis Lung-DCTD lung carcinoma) and human xenograft (MOLT4 T-cell acute lymphoblastic leukemia, MDA-MB-231 breast) tumor models; this dose achieves plasma exposures above the level needed for clinical antiparasitic activity.

**Results:** Ivermectin did not inhibit tumor growth at clinically achievable concentrations in any model tested, either as a single agent or in combination with other parasitic drugs.

**Conclusions:** Doses of ivermectin administered at low micromolar plasma concentrations sufficient to treat parasitic infections had no effect on tumor growth in any of the cancer models tested.

## Introduction

Ivermectin is considered safe and effective for the treatment of parasitic infections including onchocerciasis (river blindness), lymphatic filariasis, and intestinal strongyloidiasis [1, 2]. The drug has also shown encouraging activity in preventing the transmission of malaria [3]. In 2011, the NCI Developmental Therapeutics Program (DTP) tested the growth inhibitory activity of ivermectin in the NCI-60 human tumor cell line panel (Figure 1), but the mean LogGI_50_ value of -5.58 (equivalent to 2.6 µM) without cell-type selectivity did not meet the criteria for *in vivo* evaluation (https://dctd.cancer.gov/data-tools-biospecimens/data). The NCI-60 panel profiles of FDA-approved “standard of care” chemotherapeutic agents doxorubicin and paclitaxel are included in Figure 1 for comparison. Ivermectin was also evaluated in a screen of FDA-approved drugs against a panel of 69 lung cancer cell lines but again lacked tumor growth inhibitory activity (mean IC_50_ 6.6 µM) [4] (data available at http://sclccelllines.cancer.gov) (Supplementary Figure S1).

**Figure 1:**
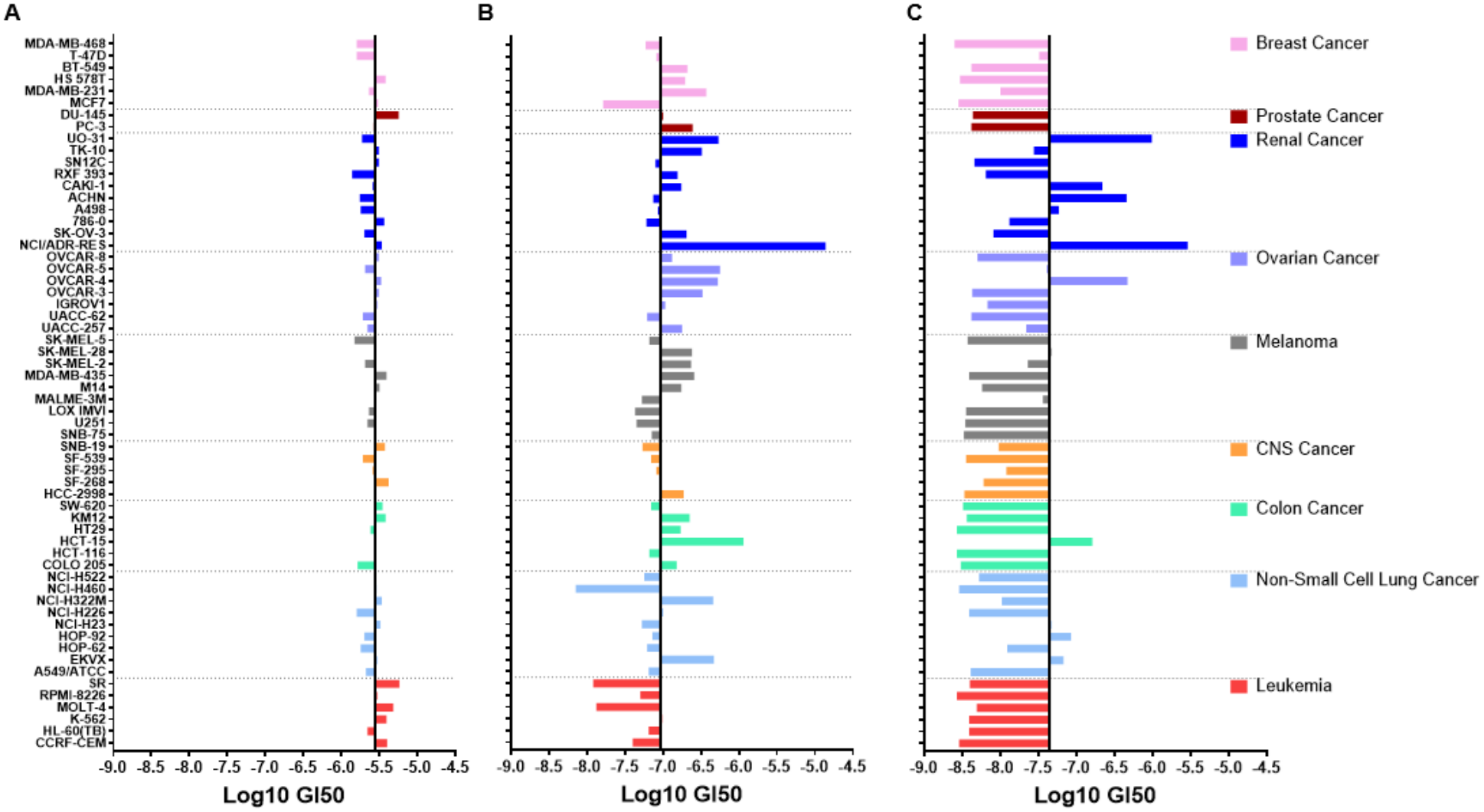
Mean graphs showing responses to (A) ivermectin, (B) doxorubicin, and (C) paclitaxel in the original NCI-60 human tumor cell line screen of nine cancer types (leukemia, non-small cell lung, colon, CNS, melanoma, ovarian, renal, prostate, and breast) grouped by histology. The tested concentrations spanned 10^-4^-10^-8^ M with an exposure period of 48 hours. Each drug is graphed against its mean Log GI50 value, representing the concentration required to reduce the growth of treated tumor cells by 50% relative to untreated cells.

Recent interest in repositioning ivermectin as an anticancer agent, specifically its activity reported in xenografted human tumor models (Table 1), as well as reports of its administration to patients with cancer including several clinical combination trials, led us to revisit the therapeutic potential of ivermectin to inhibit tumor growth over a broader range of clinically achievable concentrations *in vitro*. We evaluated ivermectin using the new NCI-60 cell line panel high-throughput screen in a 384-well format (HTS384 NCI-60) [5] both as a single agent and in combination with other anti-parasitic drugs, and in a panel of 32 patient-derived colorectal organoid models. In addition, ivermectin was tested head-to-head *in vivo* against published preclinical tumor models representing established xenograft models of human cancers passaged in immune-deficient mouse strains, as well as syngeneic mouse tumor models studied in immunocompetent strains of mice, with tumors established subcutaneously or orthotopically. The human route of administration is oral, but ivermectin was also administered via intraperitoneal (IP) injection in these studies to match the route used commonly in published experiments (Table 1).

**Table 1:** Reported antitumor activity of ivermectin published in preclinical models of human cancer with doses and schedules as published. Abbreviations: QD, once daily; IP, intraperitoneal; Q3D, once every 3 days; QOD, once every other day; IG, intragastric; PO, oral; GFP, green fluorescent protein (transfected stable cell line).

| **Histology** | **Tumor model** | **Ref.** | **Ivermectin dose / route / schedule** | **Monotherapy effect (primary tumor)** | **Effect on metastases** | **Combination partner: effect** | **Chemo comparator** | **Notes** |
|---|---|---|---|---|---|---|---|---|
| **Breast** | 4T1 | [33] | 0.12 mg IP QD (4.8 mg/kg) | Tumor growth delay | No effect | — | No | Subcutaneous implantation |
|  |  | [35, 43] | 5 mg/kg PO QD | No effect | — | Anti-PD-1: synergy on primary tumors and metastases | No | — |
|  |  | [36] | 7.5 mg/kg IP QD | Minimal tumor growth delay | — | Electro-hyperthermia: tumor growth delay | No | — |
|  | JC | [34] | 3 mg/kg QD × 21 days (route not stated) | Tumor growth delay | — | — | No | Cyclodextrin-conjugated ivermectin |
|  | MDA-MB-231 (incl. GFP-labeled MDA-MB-231-GFP) | [33] | 0.12 mg IP QD (4.8 mg/kg) | Tumor response | — | — | No | Orthotopic MDA-MB-231-GFP |
|  |  | [34] | Not tested *in vivo* | IC<sub>50</sub> 6 µM (vs. docetaxel 0.22 nM) | — | Docetaxel: synergy | *In vitro* only (docetaxel) | In *vitro only* |
| **Colorectal** | CC14 | [44] | 10 mg/kg IP QD | No effect | — | — | No | Growth delay reported only for DLD1 and HT-29; cyclodextrin-conjugated ivermectin |
|  | DLD1 | [44] | 10 mg/kg IP QD | Tumor growth delay | — | — | No | Cyclodextrin-conjugated ivermectin |
|  | HCT-8 | [45] | 1-3 mg/kg IP QD | Minimal tumor growth reduction | Reduced | — | No | — |
|  | HT-29 | [44] | 10 mg/kg IP QD | Tumor growth delay | — | — | No | Cyclodextrin-conjugated ivermectin |
| **Epithelial ovarian** | PA-1 | [46] | 1-3 mg/kg IP QOD | Modest tumor growth delay | — | Cisplatin: more pronounced activity | Yes (cisplatin) | — |
| **Esophageal squamous cell carcinoma** | KYSE30 | [30] | 25 mg/kg (no schedule given) | Tumor growth delay | — | — | No | — |
|  |  | [47] | 10 mg/kg IP (no schedule given) | Tumor growth delay | — | — | No | — |
|  | KYSE70 | [30] | 25 mg/kg (no schedule given) | Tumor growth delay | — | — | No | Toxic doses |
|  | KYSE150 | [31] | 5 mg/kg IP QD | Tumor growth delay | Modest reduction (lung) | — | No | — |
| **Gastric** | MKN1 | [48] | 10 mg/kg IP QD | Tumor growth suppression | — | — | No | Cyclodextrin-conjugated ivermectin |
| **Glioblastoma** | T98G | [28] | 40 mg/kg IP QD | Modest tumor growth delay | — | — | No | Toxic doses |
|  | U87 | [28] | 40 mg/kg IP QD | Modest tumor growth delay | — | — | No | Toxic doses |
| **Leukemia / AML** | K562 | [41] | 3 mg/kg PO QD | Tumor growth delay | — | — | *In vitro* only | Combination effect *in vitro* only |
|  | MDAY-D2 | [41] | 3 mg/kg PO QD | Modest tumor growth delay | — | Chemotherapy: tumor growth delay | *In vitro* only | Combination effect *in vitro* only |
|  | OCI-AML2 | [41] | 3-6 mg/kg PO QD | Tumor growth delay | — | Chemotherapy: tumor growth delay | *In vitro* only | Combination effect *in vitro* only |
| **Lung adenocarcinoma** | A549 | [49] | 6 mg/kg IP QOD | Modest tumor growth delay | — | — | No | — |
| **Melanoma** | B16-F10 | [39] | 10 mg/kg PO QD | No effect | Reduced (lung) | — | No | — |
|  | RMA (mouse lymphoma) | [40] | 12.5 mg/kg IP Q3D | Modest tumor growth delay— | — | Anti-PD-1: modest tumor growth delay | No | — |
| **Bladder** | 5637 | [29] | 2.5-5 mg/kg IP QDx3W | Tumor growth delay | — | — | No | — |
| **Multiple myeloma** | ARD-luc | [50] | 2 mg/kg IP QD | Modest tumor growth delay | — | Bortezomib: enhanced activity | Yes (bortezomib) | — |
| **Nasopharyngeal carcinoma** | CNE-1 | [51] | 3.25 mg/kg IP QD | Tumor growth delay | — | — | No | Not significant |
|  | HONE-1 | [51] | 3.25 mg/kg IP QD | No statistically significant tumor growth delay | — | — | No | Not significant |
| **Osteosarcoma** | 143B (primary tumor) | [52] | 10 mg/kg IP QD | Modest tumor growth delay | — | — | Not stated | — |
|  | 143B-luc (metastasis) | [52] | 10 mg/kg IP QD | — | Reduced (lung) | — | Not stated | — |
|  | HOS-143B | [53] | 0.5 mg/kg IP QD | Tumor growth delay | — | Doxorubicin: synergy | Yes (doxorubicin) | — |
| **T-cell lymphoma** | DL | [32] | 20 mg/kg IP QD | Reduced peritoneal tumor burden | Reduced (liver) | — | No | — |
|  | RMA | [40] | 12.5 mg/kg IP Q3D | Modest tumor growth delay | — | Anti-PD-1: enhanced tumor growth delay | No | — |
| **Pancreatic** | PANC1 | [54] | 5 mg/kg IP 2x/week | Tumor growth delay | — | Gemcitabine: enhanced growth delay | Yes (gemcitabine) | — |
| **Ovarian** | TOV-21G | [49] | 5-10 mg/kg PO QD | Tumor growth delay | — | — | Yes (cisplatin): as active as ivermectin | Treated 24 hr after cell implantation |

## Materials and Methods

### Study drugs

Ivermectin (NSC755843) was purchased from Ontario Chemicals (Guelph, Ontario, Canada), Sigma-Aldrich (St. Louis, MO), Chemietek (Indianapolis, IN), or obtained from the Developmental Therapeutics Program (DTP) Chemical Repository (DCTD, NCI, Rockville, MD). Cyclophosphamide (NSC26271), doxorubicin (NSC123127), and paclitaxel (NSC125973), were purchased from Starks Associates LLC (Piscataway, NJ), Pharmacia, Inc. (Peapack, NJ), and the NIH Division of Veterinary Research Pharmacy (Bethesda, MD), respectively. Abamectin (NSC758202) was purchased from Sigma-Aldrich. Fenbendazole (NSC757824), mebendazole (NSC757838), staurosporine (NSC755774), and gemcitabine (NSC613327) were obtained from the DTP Chemical Repository. All study agents were demonstrated to be >95% pure by the vendor or the Laboratory of Synthetic Chemistry, Frederick National Laboratory for Cancer Research (FNLCR).

### HTS384 NCI-60 single agent and combination screen

Preparation and quantification of the HTS384 NCI-60 cell line panel for screening was performed as described [5]. All single agents were evaluated in eight technical replicates with agent combinations tested in six technical replicates. Controls in each assay microplate included the DMSO vehicle (0.25% (v/v), final [*n* = 16]), 100% cytotoxicity (1 µM staurosporine (NSC755774) and 3 µM gemcitabine (NSC613327) [*n* = 8]). Following the delivery of 100 nL DMSO into the wells of the time zero microplates, cell viability was assessed by CellTiter-Glo 2.0 (Promega Corporation, Madison, WI) according to the manufacturer’s protocol. After dispensing controls and test agents into the assay microplates, they were returned to the incubator and maintained at 37 °C with 5% CO_2_ and 95% relative humidity for 72 h prior to the cell viability endpoint. To assess cell viability, 40 µL of CellTiter-Glo 2.0 per well were dispensed with a LGR Precise Drop II dispenser (Let’s Go Robotics, Inc., Carlsbad, CA) and luminescence was measured using a PHERAstar FSX microplate reader (BMG LABTECH, Cary, NC). Samples of the NCI-60 cell lines were collected at regular intervals for short tandem repeat (STR) profiling and mycoplasma testing by Labcorp (Laboratory Corporation of America Holdings, Burlington, NC) to confirm their authenticity and integrity.

### Patient-derived organoid culture

Thirty-two patient-derived colorectal organoid models were obtained from the NCI Patient-Derived Models Repository (PDMR) [6], which provides information on originator patient medical and prior treatment history and tumor mutations. Organoids were cultured at 37 °C and 5% CO_2_ with 95% humidity according to the PDMR standard operating procedures [6]. Complete growth media along with recipes for each model are available on the PDMR Website and included in Supplementary Table S1.

Cryopreserved stock vials were thawed and expanded in 100 µL domes of Cultrex reduced growth factor (RGF) basement membrane extract, type 2 (BME2, Bio-Techne, Minneapolis, MN) under model-appropriate growth conditions. Organoids were cultured without 10 µM Y-27632 dihydrochloride for at least two passages prior to the screen. Samples of the organoids were collected at regular intervals for STR profiling and mycoplasma testing (Labcorp) to confirm their authenticity and integrity.

### Patient-derived organoid screen

Following dissociation of organoids with Dispase II (Gibco/Thermo Fisher, Waltham, MA), organoids were passed through 150 µm filter units (pluriStrainer 150 µm (Cell Strainer), pluriSelect Life Science, Leipzig, Germany) and counted using PD-300 slides on a Cellometer K2 (Revvity, Waltham, MA). Organoids were inoculated in 40 µL volumes into the wells of 384-well black/clear, flat-bottom, cell-repellent surface microplates (Greiner Bio-One, Monroe, NC) in organoid model-specific media containing 5% BME2 at the model-specific optimized seeding density (Supplementary Table 1).

Study drugs were prepared as 800x stock solutions with DMSO in Echo-qualified polypropylene 384-well microtiter plates (Beckman Coulter Life Sciences, Indianapolis, IN). Twenty-four hours after inoculation, ivermectin was delivered as a 10-point concentration series in addition to controls including a 4-point concentration series of doxorubicin, vehicle control (DMSO, *n* = 30) and cytotoxic control (5 μM staurosporine and 3 μM gemcitabine, *n* = 14). Treatments were dispensed across each plate at 100 nL (final DMSO concentration of 0.25%) using an Echo 655 acoustic liquid handler (Beckman Coulter Life Sciences). After 168 h of incubation at 37 °C with 5% CO_2_ and 95% humidity, viability was assessed using CellTiter-Glo 3D (Promega) according to the manufacturer’s instructions. Using a LGR Precise Drop II dispenser (Let’s Go Robotics, Inc., Carlsbad, CA), 40 µL of CellTiter-Glo 3D were dispensed per well and luminescence was measured using a PHERAstar FSX microplate reader (BMG LABTECH, Cary, NC).

### High-throughput screen microplate acceptance criteria and results analysis

All luminescence measurements were imported into custom Microsoft Excel spreadsheets for analysis. The assay performance of high-throughput screens was assessed for each microplate by the Z’-factor, calculated from the high- and low-signal control wells [7]. For the studies reported here, the prespecified acceptance criterion was Z’-factor ≥ 0.4 [8]. If the initial Z’-factor was < 0.4, control technical replicates were evaluated to identify and exclude technical outliers. Modified Z-scores were separately calculated from the high- and low-signal control replicates as described [9]. Data points with a modified z-score greater than ±3.5 were considered outliers. Microplates with recalculated Z’-factor values ≥ 0.4 were retained; microplates with Z’-factor values < 0.4 were excluded.

The percentage growth of NCI-60 cell lines at each of the test agent concentrations was calculated as described previously [5]. Percent viability was calculated from raw luminescence data by normalization to the DMSO vehicle control.

### Cell lines for *in vivo* studies

Three murine cancer cell lines: 4T1 mammary gland malignant neoplasm (RRID: CVCL_0125), B16-F10 melanoma (RRID: CVCL_0159), and Lewis Lung-DCTD (lung carcinoma); and two human cancer cell lines: MOLT4 T-cell acute lymphoblastic leukemia (RRID: CVCL_0013), and MDA-MB-231 breast adenocarcinoma (RRID: CVCL_0062) were purchased from the American Type Culture Collection (ATCC, Manassas, VA) or obtained from the DCTD Tumor Repository (Frederick, MD). Prior to implantation into mice, each cell line was tested for mycoplasma and other pathogens by the DCTD Tumor Repository [10] using methods described in the Repository Catalog. Each cell line was authenticated by STR DNA analysis using AmpFLSTR Identifiler (Applied Biosystems, Waltham, MA).

### Animal studies

All animal studies were conducted at the Biological Testing Branch, DCTD, NCI at the FNLCR, which is accredited by the Association for Assessment and Accreditation of Laboratory Animal Care (AAALAC) International and follows the USPHS Policy for the Care and Use of Laboratory Animals. All animal experiments were conducted according to an approved animal care and use committee (NCI at Frederick Animal Care and Use Committee) protocol in accordance with procedures described in the “Guide for Care and Use of Laboratory Animals, 8^th^ Edition” [11].

### Determination of ivermectin maximum tolerated dose (MTD)

Ivermectin was administered to non-tumored female NSG-mice (NOD.Cg-Prkdc^scid^Il2rg^tm1Wjl^/SzJ; NCI Animal Production Program, Frederick, MD), 3 animals per group,at a dose of 5, 7.5, or 10 mg/kg, by either the oral (PO) or intraperitoneal (IP) route once daily for 5 days (QD5), with 2 days of rest followed by another 5 days of dosing; the dose range was informed by DTP historical data showing neurotoxicity with a single dose of 12.5 mg/kg (Supplementary Materials). Vehicle control (10% DMSO in saline) was administered on the same route and schedule.

### Xenograft and syngeneic tumor model efficacy studies

The MOLT4 human cancer cell line for xenograft studies was implanted by subcutaneous injection into the flanks of sex-matched NSG mice at a density of 1.0x10^7^ cells in 0.1 mL of serum free media plus penicillin/streptomycin [12]; MDA-MB-231 cells were implanted orthotopically into the mammary fat pad. Murine cancer cell line suspensions for syngeneic studies were implanted by subcutaneous injection into the flanks of sex-matched, strain-matched C57BL/6 or BALB/c mice [12]; Lewis Lung-DCTD cells were implanted at a density of 2.5x10^6^ cells, B16-F10 at a density of 5.0x10^6^ cells, and 4T1 cells were implanted orthotopically into the mammary fat pad at a density of 1.0x10^6^ cells.

Mice were housed in sterile individually ventilated polycarbonate cages on RAIR HD SuperMouse 750™ ventilated racks outfitted with automatic watering and HEPA-filtered supply and exhaust air (Lab Products, Aberdeen, MD). All animals were maintained in a strict barrier facility on a 12-hr light/dark cycle and were provided with sterilized food *ad libitum*.

Mice were staged to a median tumor size of 100 mm^3^, at which time the animals were randomized into treatment groups using a commercial software program (Study Director, Studylog Systems, Inc.). Tumor size was monitored over time by pre-scheduled bidirectional caliper measurements, and the tumor volumes (mm^3^) were calculated as (tumor length in mm × [tumor width in mm]^2^)/2 [13].

An ivermectin dose of 7.5 mg/kg (10% DMSO in saline) was administered QD5 IP or oral followed by a 2-day rest then one additional QD5 cycle. Dosing was extended to five cycles for the slower growing MDA-MB-231 model. Each study included a chemotherapeutic drug as a reported positive control: doxorubicin (0.9% saline pH-adjusted to 3.0 using 1N HCl) 5 mg/kg once a week for 5 weeks via intravenous (i.v.) injection for the MDA-MB-231 model, 6 mg/kg, once every 4 days for 4 weeks i.v. for the 4T1 model; paclitaxel (12.5% ethanol/12.5% Cremophor/75% 5% dextrose in water) 15 mg/kg i.v. QD5, rest 2 days, QD5; cyclophosphamide (saline) 100 mg/kg via IP injection QD5, rest 2 days, QD5 or 90 mg/kg, once every 4 days for 3 weeks for the MOLT4 model. Groups of mice were also assigned to receive vehicle control following the same dosing schedule as the corresponding test drug.

### Ivermectin plasma pharmacokinetics

For single dose studies, 24 female athymic nude mice (nu/nu NCr; Animal Production Program, NCI Frederick, Frederick, MD) were administered 10 mg/kg ivermectin IP or orally. Blood was collected from 3 mice at each timepoint: pre-dose, 30 minutes and 1, 2, 4, 7, 16, 24, and 48 hours after dosing. For multiple dose studies, 12 female C57BL/6 mice were administered 7.5 mg/kg ivermectin IP or orally once a day for 4 days (QDx4). Blood samples were collected from 3 mice at 4 time points: pre-dose, 4 hours post dose 1, immediately prior to dose 3, and 24 hours post dose 4. Blood samples were placed into heparinized tubes; plasma was collected after centrifugation at 1000xg for 10 minutes, then frozen at -80 °C until analysis.

Ivermectin plasma levels were measured as described [14]. Briefly, 25 µL of thawed plasma, either spiked plasma standards or plasma samples, was mixed with 75 µL of a solution containing 2:1 acetonitrile:methanol (v:v) with 0.01 µM abamectin (internal standard) then vortexed for 1min; 85 µL of the clear supernatant was transferred to an injection vial from which 4 µL was used for analysis.

Liquid chromatography-mass spectrometry analysis (LC-MS) was performed on a Q-Exactive Plus MS equipped with a Vanquish LC (Thermo Scientific, San Jose CA). Compounds were separated on a 3.5 µm Xterra MS C18 column (2.1 x 150 mm) (Waters, Milford MA). The gradient mobile phase used to elute ivermectin consisted of A; 8 mM NH4-Formate in water, and B; 4:4:1 acetonitrile:methanol:isopropanol (v:v:v). Initially, the composition was 35% A, 65% B held for 1minutes, then ramped to 3% A, 97% B over 9 minutes, then held at 3% A and 97% B for 6 minutes and returned to 35% A, 65% B for 5min. The flow rate was 0.25 mL /minute. The MS was operated in positive ion mode and the mass transitions used were 892.5→307.2263 (ivermectin) and 890.5→305.2107 (abamectin). Plasma standards spiked with known amounts of ivermectin gave a linear dose response over the range of 5 to 0.001 µM, the lower limit of quantitation.

### Statistical analysis

Regression analysis and descriptive statistics, including mean, standard deviation (SD), standard error of the mean (SEM), and coefficient of variation (CV), were performed using Microsoft Excel and GraphPad Prism (version 10.1.1).

## Results

Ivermectin did not inhibit tumor cell growth at clinically achievable concentrations in panels of *in vitro* models. Over a 5-log range from 0.01 to 100 µM, the median GI_50_ in the HTS384 NCI-60 cell line panel of 9 cancer histologies was > 3 µM (Figure 2A), considerably higher than the plasma concentration of 0.05 µM that confers antiparasitic activity [15, 16]. Similarly, there was no effect on viability over clinically achievable ivermectin concentrations in the panel of 32 colorectal organoid models (Figure 2B); an apparent potency shift between organoids cultured in media with or without serum is attributed to ivermectin serum binding [17]. Graphs showing the viability of each organoid model after treatment with ivermectin or the active chemotherapeutic drug doxorubicin are included in Supplementary Figure S2.

**Figure 2:**
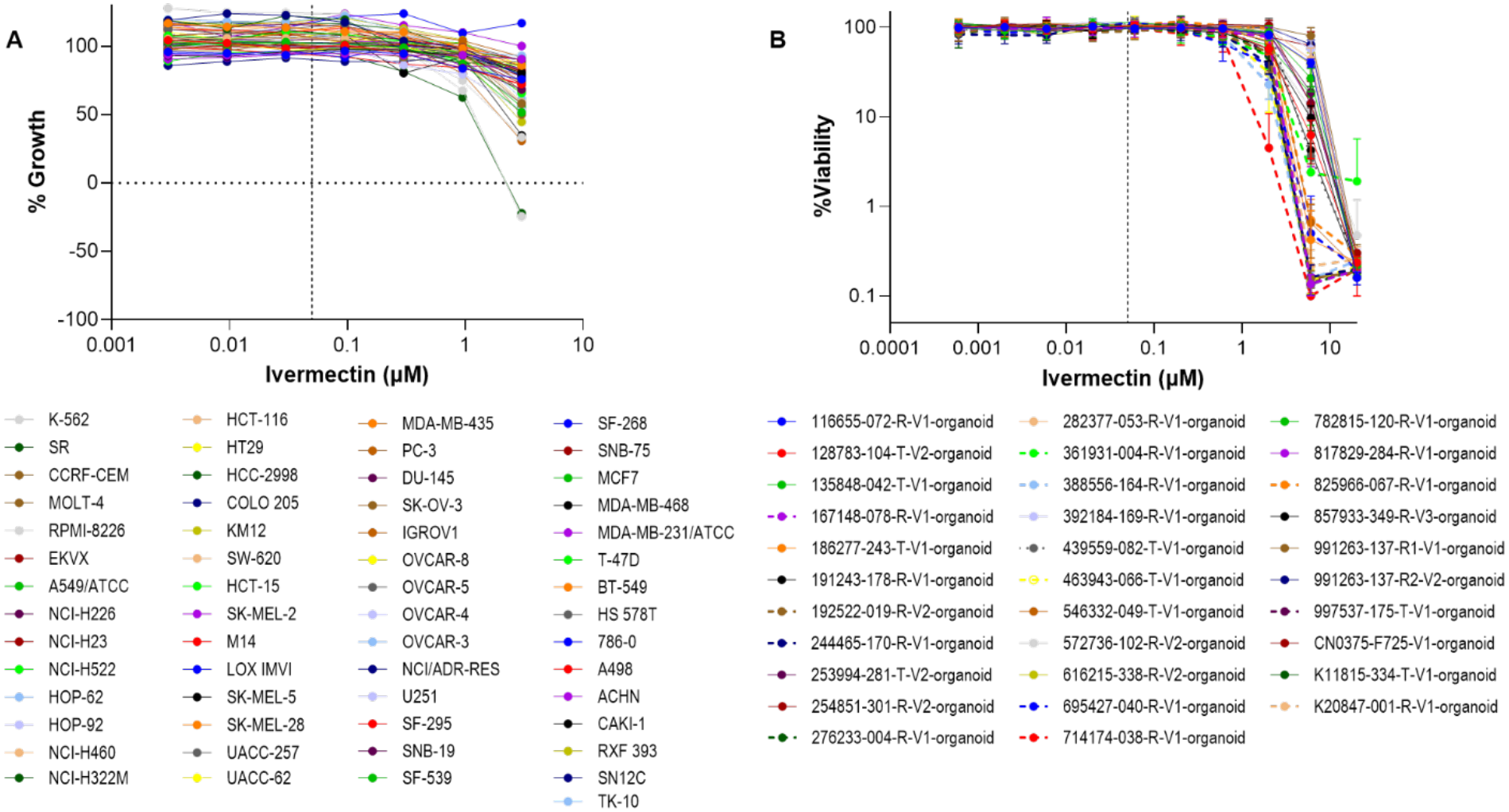
Ivermectin does not demonstrate anticancer activity at clinically relevant concentrations in panels of *in vitro* models. (A) Concentration-dependent responses from the HTS384 NCI-60 panel (leukemia, non-small cell lung, colon, central nervous system, melanoma, ovarian, renal, prostate, and breast cancer lines); graphs show the mean of eight technical replicates. (B) Concentration-dependent responses of 32 patient-derived colorectal organoid models (mean ± SD, *n* = 4). Vertical dotted lines in (A) and (B) represent the clinical C_max_ concentration of 0.05 µM that confers antiparasitic activity.

The ivermectin MTD was established at 7.5 mg/kg in NSG mice based on signs of distress, specifically a scruffy, ruffled coat appearance at the 10 mg/kg dose following both oral and IP dosing on days 4 and 8, respectively; both groups recovered by study day 12. Body weights are provided in Supplementary Figure S3 and Supplementary Table S2. At the 7.5 mg/kg dose, ivermectin had no tumor growth inhibitory activity relative to vehicle control in any of the human and mouse models tested following either oral or IP administration on a QD5 schedule (Figure 3); %T/C growth metrics are provided in Supplemental Table S2. The drug was well tolerated over the study period, with no ivermectin-treated animal losing greater than 20% of its body weight (Supplementary Figure S4). Chemotherapeutic drug positive controls caused significant tumor growth inhibition in 4 of 5 animal models tested: doxorubicin had an optimal %T/C of 32.7 (Day 35) in the MDA-MB-231 xenograft model (Figure 3E); cyclophosphamide had an optimal %T/C of 12.9 (Day 19), 25.6 (Day 17), and 1.2 (Day 30), in the B16-F10 (Figure 3B), Lewis Lung-DCTD (Figure 3C), and MOLT4 models (Figure 3D), respectively (%T/C values are provided in Supplementary Table S2). Neither doxorubicin nor paclitaxel demonstrated activity in the 4T1-syngeneic model (Figure 3A).

**Figure 3:**
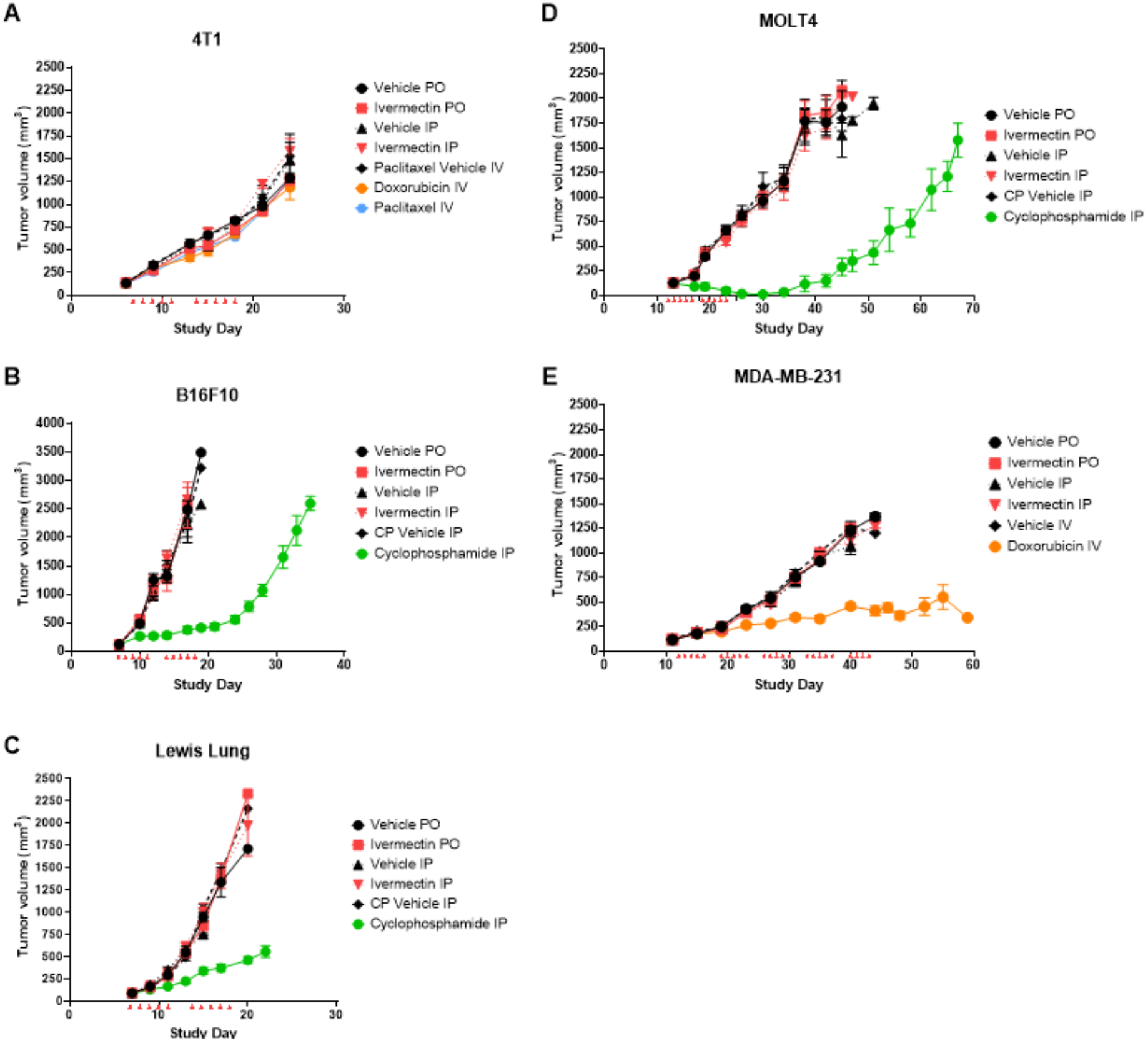
Tumor volumes in human and mouse models following treatment with 7.5 mg/kg ivermectin: (A) 4T1, (B) B16-F10, (C) Lewis Lung-DCTD, (D) MOLT4, (E) MDA-MB-231. Standard-of-care chemotherapy control drugs are indicated in the figure. Days of ivermectin dosing are indicated along the X-axis. (A): Doxorubicin 5 mg/kg once a week for 5 weeks, paclitaxel 15 mg/kg once every 5 days for 2 weeks. (B, C): Cyclophosphamide (CP) 100 mg/kg once every 5 days for 2 weeks. (D): Cyclophosphamide 6 mg/kg, once every 4 days for 4 weeks. (E): Doxorubicin 5 mg/kg once a week for 5 weeks. Error bars reflect standard error of the mean for the vehicle control groups (*n* = 16) and all other treatment groups (*n* = 8).

### Single and repeat-dose pharmacokinetics

Systemic exposure in athymic nude mice after a single 10 mg/kg oral or IP dose of ivermectin was sufficient to achieve low micromolar plasma concentrations (Figure 4); C_max_ values after oral and IP dosing were 1.5 and 3.1 µM, respectively, at 4 hours post-dose, with an AUC_0-48_ of 20 and 24 µM*hr, respectively. Ivermectin trough levels were maintained at or above ∼0.5 µM following IP and oral doses of 7.5 mg/kg in repeat dose studies, approximately 10-fold higher than the clinical C_max_. Full pharmacokinetic data are included in Supplementary Table S3.

**Figure 4:**
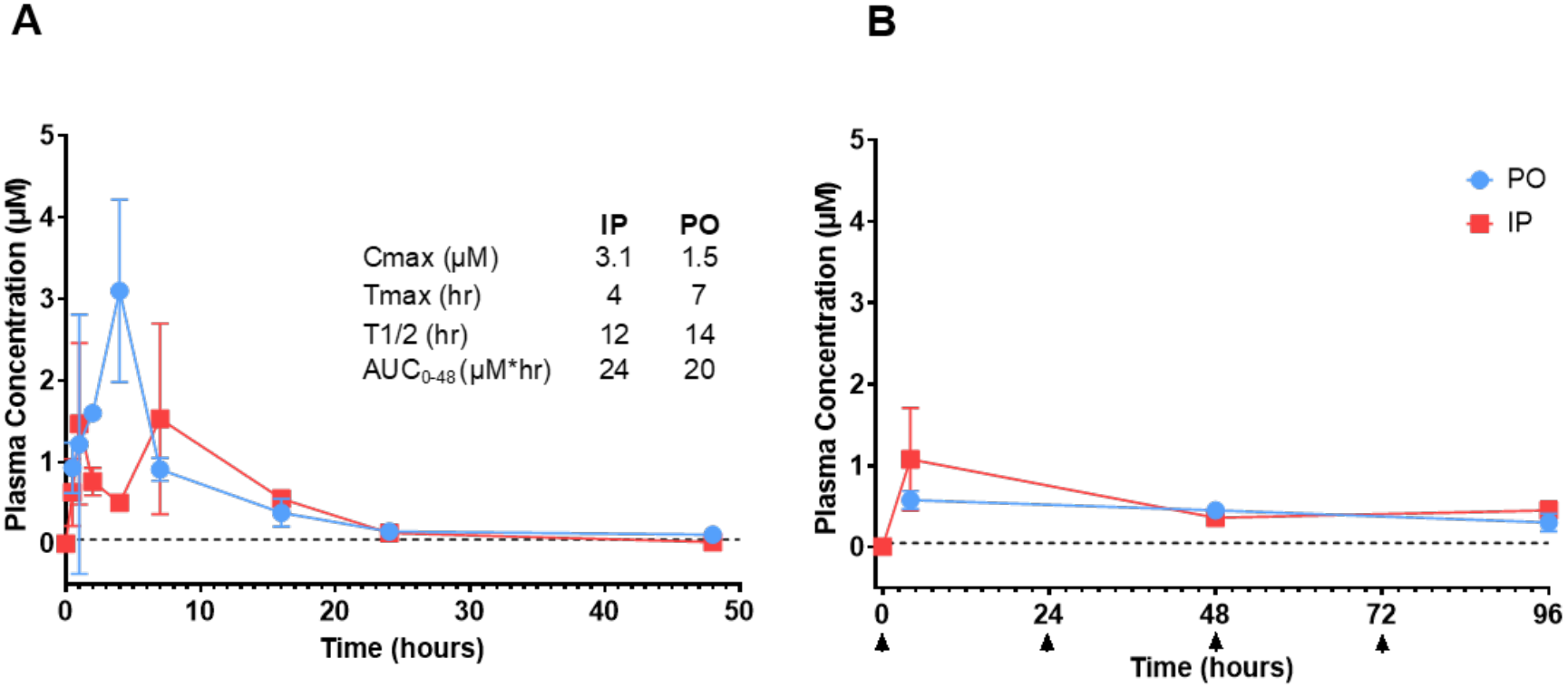
Pharmacokinetics of ivermectin following single 10 mg/kg dosing in athymic nude mice (A) and repeated 7.5 mg/kg daily dosing in C57BL/6 mice (B) showing exposures consistent with activity. Arrows in B represent daily doses. Error bars reflect standard deviation (*n*=3 mice/group). Dotted lines represent the clinical plasma concentration of 0.05 µM that confers antiparasitic activity.

### *In vitro* efficacy of ivermectin combinations

Based on a report of patients with cancer prescribed off-label ivermectin compounded with the antiparasitic agent mebendazole (25 mg ivermectin, 250 mg mebendazole), we evaluated this combination *in vitro*. Neither of these drugs nor a related benzimidazole-class antiparasitic drug fenbendazole had growth inhibitory activity as single agents or in combination in the HTS384 NCI-60 cell line panel (Figure 5A). The *in vitro* concentrations of ivermectin and mebendazole covered the human plasma C_max_ values obtained from the respective FDA prescribing information [18, 19] (Figure 5B). Quantifying just the 4 x 4 matrix of combination data, encompassing the clinically relevant range, demonstrated that tumor cell growth was comparable to vehicle control (indicated with a black square in Figure 5A, 0.003 – 0.1 µM of ivermectin plus 0.01 – 0.3 µM fenbendazole or mebendazole, respectively) (Figure 5C).

**Figure 5:**
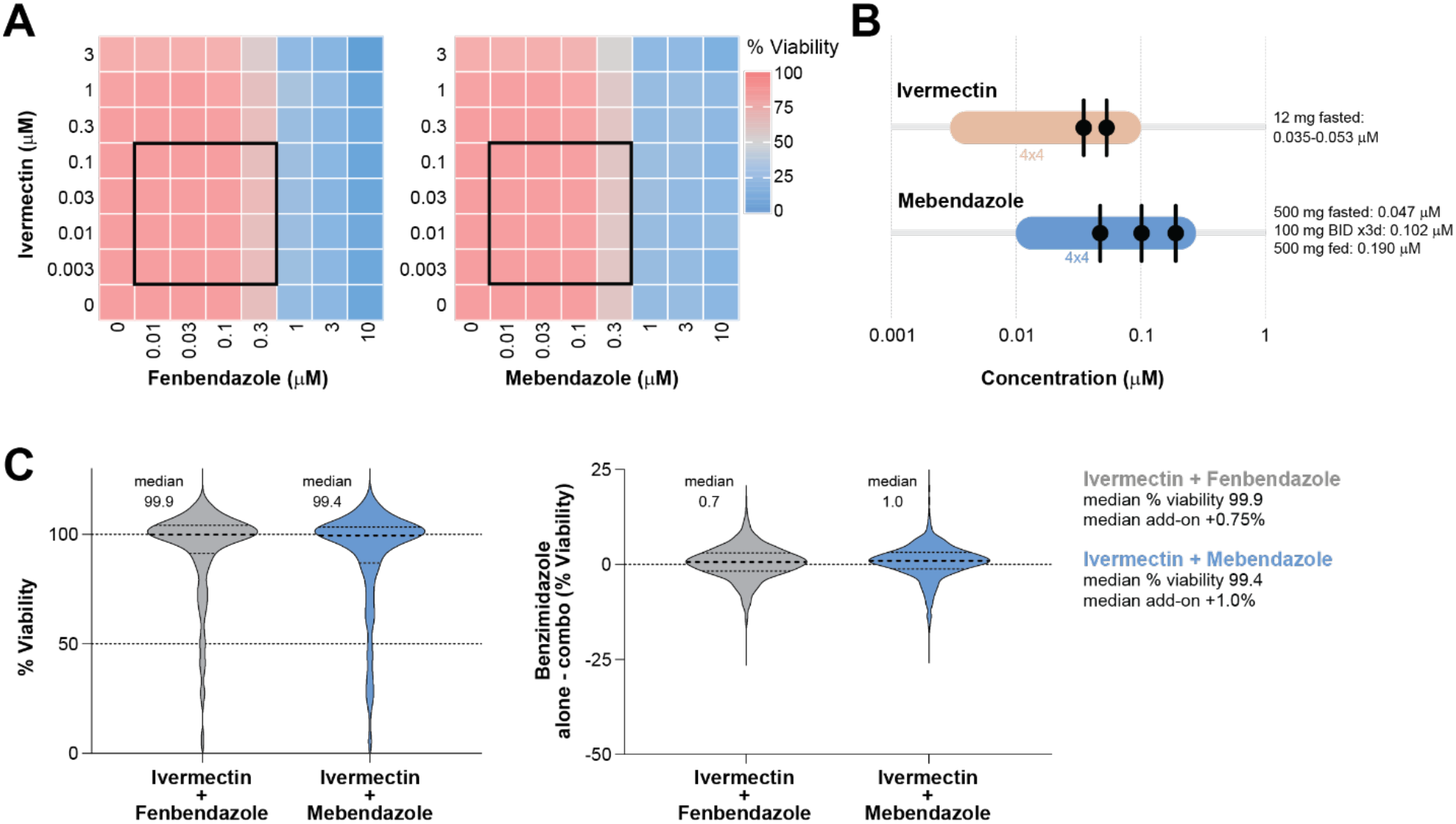
Fenbendazole or mebendazole do not potentiate ivermectin at clinically relevant concentrations *in vitro.* (A) Median viability response surfaces for ivermectin plus fenbendazole or mebendazole across NCI-60 cell lines. Viability is the endpoint readout and blue indicates reduced % viability, while red indicates comparable viability to the vehicle control. Black outlines mark the 4 × 4 combination matrix nonzero concentration test samples summarized in (C). (B) Human plasma C_max_ values for ivermectin and mebendazole from the FDA prescribing information overlaid on the *in vitro* concentration ranges summarized in (C): 0.003–0.1 µM ivermectin and 0.01–0.3 µM mebendazole. Ivermectin anchors span 0.035–0.053 µM after 12 mg fasted dosing. Mebendazole anchors are shown for 500 mg fasted dosing (0.047 µM), 100 mg twice daily for 3 days (≤0.102 µM), and 500 mg fed dosing (0.190 µM). (C) Percent viability and matched ivermectin add-on distributions across the 4 × 4 combination matrix. Add-on was calculated as matched % viability (benzimidazole alone) − % viability (combination). The median was near zero, indicating that there was no growth inhibition from adding benzimidazole to ivermectin.

## Discussion

There is considerable need for new drugs to treat patients with cancer. For more than 50 years, the NCI DTP has applied rigorous experimental conditions to interrogate candidate cancer drugs—historically in *in vitro* cell culture and human tumors engrafted into immunocompromised mice [20, 21]—before moving the most active agents into first-in-human studies. The NCI has been instrumental in developing a considerable number of the chemotherapeutic drugs approved by the FDA for patients with cancer ([Enhancing Drug Discovery and Development - NCI](https://www.cancer.gov/research/areas/treatment/enhancing-drug-discovery)).

Ivermectin is a remarkably effective antiparasitic drug that selectively binds invertebrate glutamate-gated chloride ion channels in nerve and muscle cells and causes hyperpolarization that leads to parasite paralysis and death [22]. Single doses of 150-200 µg of ivermectin per kg of body weight may be sufficient to clear strongyloidiasis and onchocerciasis infection [18]. Higher doses can be toxic. Ivermectin plasma concentrations above 1 µM can impair the activity of several vital vertebrate membrane-associated protein targets [23], with serious neurological toxicities associated with disruption of P-glycoprotein (ABCB1/MDR1) transporter function, even from limited exposures [24, 25].

Preclinical studies published thus far have explored the use of ivermectin in human and xenograft models of cancer with mixed results (Table 1). To understand whether there was true promise for repurposing ivermectin for treating cancer patients, we sought to test it in our own laboratories to replicate data presented by others as well as to compare it against gold-standard chemotherapy drugs over a range of physiologically relevant doses. Pharmacokinetic evaluation confirmed that *in vivo* exposures exceeded the clinical C_max_ over the study period. Using established *in vitro* and *in vivo* models previously employed to support the development of numerous cancer drugs, we found no evidence that ivermectin had antitumor activity that would warrant further exploration for use in cancer patients.

There are several possible reasons for the discordance of our findings from those of other groups. Drug purity, formulation, and consistency can vary, cell line provenance is a recognized cause of lack of reproducibility, exposures may not be sufficient, and the size and anatomical site of implanted tumor at study initiation can affect response. There are considerable species and breed differences in ivermectin sensitivity [24], exemplified by variations in mouse strain exposures reported following treatment for chronic mite infestation [26]. Omansen reported an MTD of 30 mg/kg from oral administration in female BALB/c mice [27], and Liu and colleagues report daily administration of 40 mg/kg for 3 weeks [28], greater than the MTD of 7.5 mg/kg in NSG mice reported here. There are differences too in reported mechanism of action, with several groups for example demonstrating that ivermectin induces apoptosis [29–32] while others report that it does not [33, 34].

Syngeneic murine 4T1 and human MDA-MB-231 tumor models are commonly used for testing ivermectin efficacy *in vitro* and *in vivo* against triple-negative breast cancer (TNBC) (Table 1). Data from other laboratories showed tumor growth reduction in MDA-MB-231 xenografts with ivermectin administered as a single agent [33], whereas our results comparing doxorubicin to ivermectin clearly demonstrated tumor growth control only with doxorubicin, with ivermectin having no effect. The orthotopic TNBC model 4T1 showed tumor growth control when ivermectin was combined with other therapeutic modalities such as an immune checkpoint inhibitor [35] or electro-hyperthermia [36], but neither study included a chemotherapy drug as a control. Our subline of 4T1 (ATCC, CRL-2539) proved resistant to ivermectin as well as paclitaxel and doxorubicin, something that may be explained by lineage differences [37, 38]. Juarez and colleagues noted that response in MDA-MB-231 tumor models can be enhanced by combining docetaxel with ivermectin [34]; however, in view of the *in vitro* ivermectin IC_50_ of 6 µM and docetaxel IC_50_ of 0.22 nM for this tumor, ivermectin’s contribution to a combination antitumor effect cannot be assessed safely *in vivo* due to the high doses needed to obtain these concentrations.

A study using the B16-F10 melanoma model showed that while ivermectin did not inhibit growth of the primary tumor, it did reduce secondary lung metastases [39]. Yang and colleagues also noted a modest reduction in B16-F10 melanoma tumor volume in C57BL/6 mice treated with single-agent ivermectin or anti-PD-1 therapy, with an increased response from the combination [40]. We examined sections of lungs collected from B16-F10 mice, but baseline metastasis levels were too low in the vehicle control group to assess any effect (data not shown); we did not perform a formal study involving excision of the primary tumor to allow sufficient time for any metastatic tumors to grow. In our analysis, although the primary tumors did not grow during cyclophosphamide treatment in this model, the ivermectin-treated tumors continued to progress at the same rate as the vehicle control.

To expand the tumor types tested, we used the xenograft model MOLT4, a human acute lymphoblastic leukemia (ALL) cell line, and the mouse syngeneic model Lewis Lung carcinoma. Ivermectin had no effect on tumor growth, but both models were highly responsive to cyclophosphamide. The literature reports modest effects of ivermectin in other models, with K562, OCI AML2, and MDAY-2 showing a delay in tumor growth when compared to vehicle control [41]. Synergy *in vitro* was reported from combining cytarabine or daunorubicin with ivermectin, but no *in vivo* data were presented. The authors reported only a small difference in cytotoxicity when normal hematopoietic cells were compared to primary acute myeloid leukemia (AML) cells, suggesting that ivermectin’s potential hematologic toxicity could preclude its clinical use for leukemia/lymphoma cancers [41].

Our *in vitro* testing results also demonstrate that ivermectin does not possess anticancer activity at clinically relevant concentrations across the 60-cell line panel of the HTS384 NCI60, a high-throughput assay with a 72-hour drug exposure period (Figure 2A) or the original NCI-60 screen with a 48-hour exposure period (Figure 1). These results are consistent with earlier *in vitro* results from a study of 69 lung cancer cell lines [4]. Ivermectin was also inactive at clinically relevant concentrations in a panel of 32 patient-derived colorectal organoid models (Figure 2B). Finally, combining ivermectin with benzimidazole-class antiparasitic drugs, reflecting off-label use of these drugs in patients with cancer, similarly failed to have any effect on tumor cell growth.

In summary, our experiments reveal that clinically relevant doses of ivermectin lacked therapeutic benefit across a range of murine tumor models *in vivo*, which supports its lack of efficacy at clinically achievable drug concentrations across several different *in vitro* tumor cell line screening systems. While activity in mouse models of cancer does not always translate to activity in human patients, agents that lack activity in *in vitro* human models and mouse models have historically demonstrated little clinical potential [42] [21]. These data do not provide support for further clinical evaluation of ivermectin in patients with cancer.

## Acknowledgments

We thank Carley Martinez, Tiffanie Chase-Miner, Howard Stotler, Lily Baker, and Kelly Dougherty for their expert care and management of the study animals throughout the preclinical studies, Mike Mullendore for STR profiling, Kimberly Hill for pharmacokinetic analysis, and Laura Kuhlmann for assistance with figures.

## Data availability

All data are provided within the manuscript or supplementary information files.

## Supplementary Materials

### Supplementary Figures

**Supplementary Figure S1:**
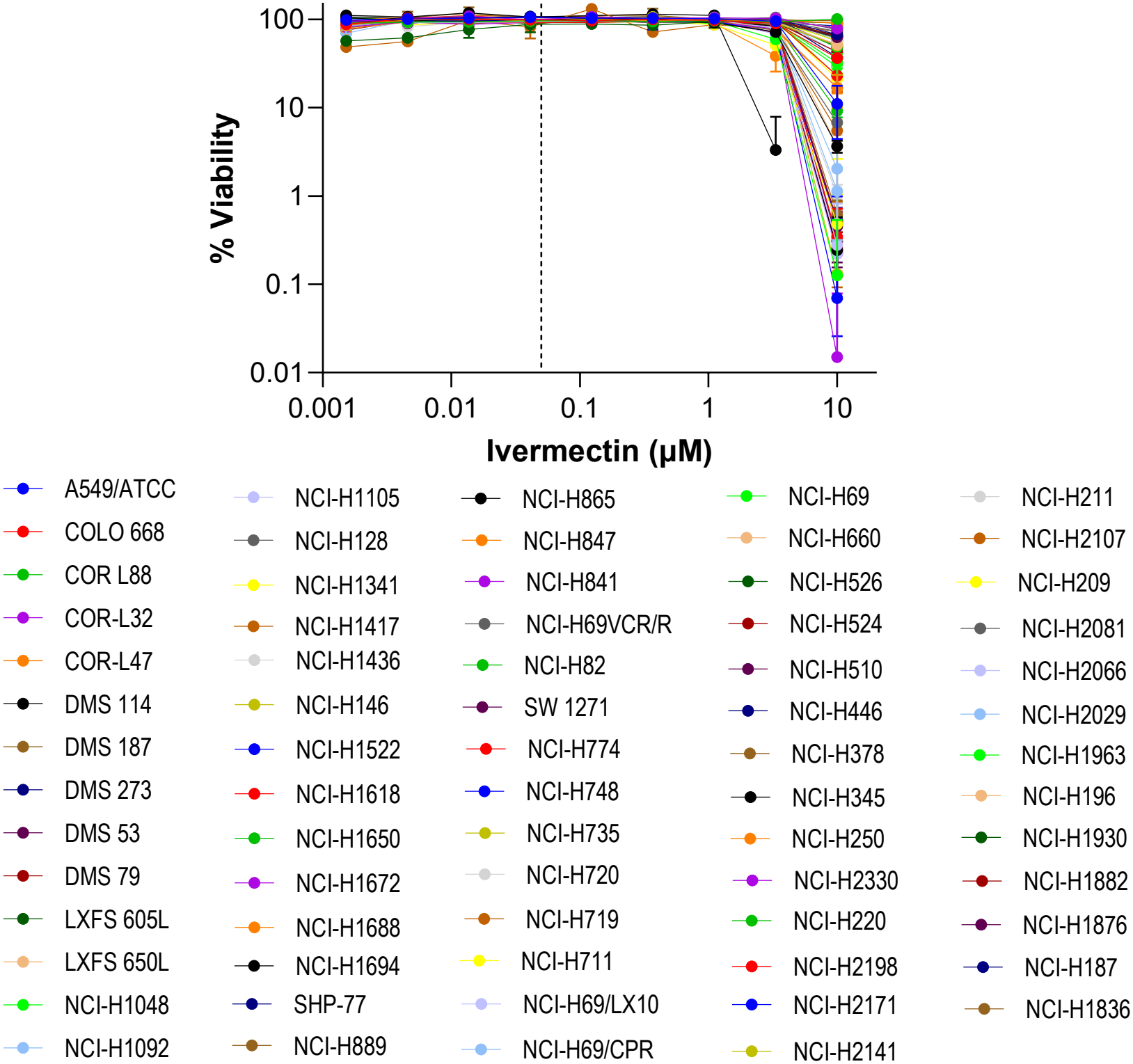
Concentration-dependent responses of 69 lung cancer cell lines (indicated in the figure) to ivermectin relative to vehicle control (mean ± SD, *n* = 3). The vertical dotted line represents the ivermectin clinical C_max_ of 0.05 µM associated with antiparasitic activity in humans [1]. Data were originally published in [2] and are available at http://sclccelllines.cancer.gov.

**Supplementary Figure S2:**
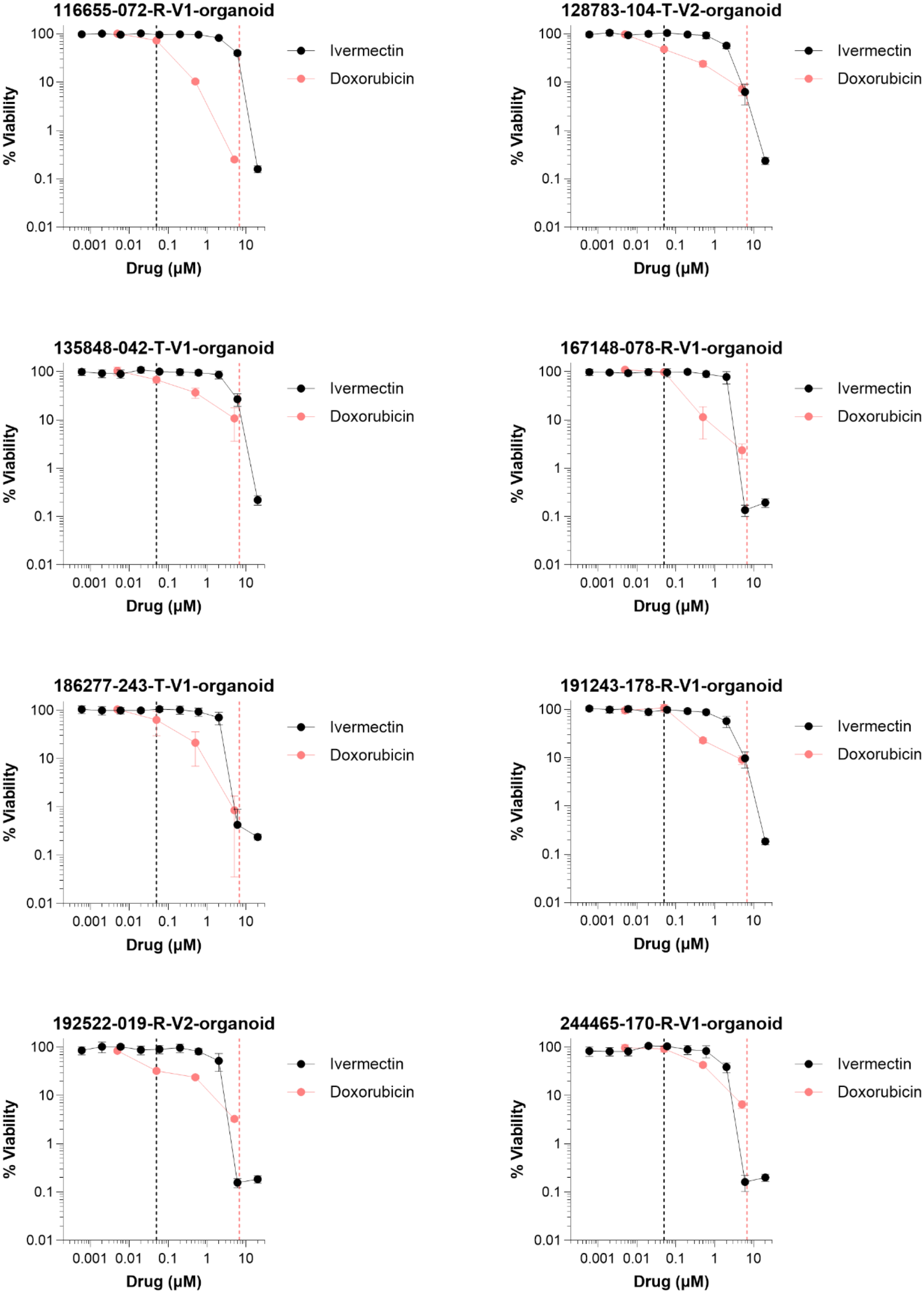
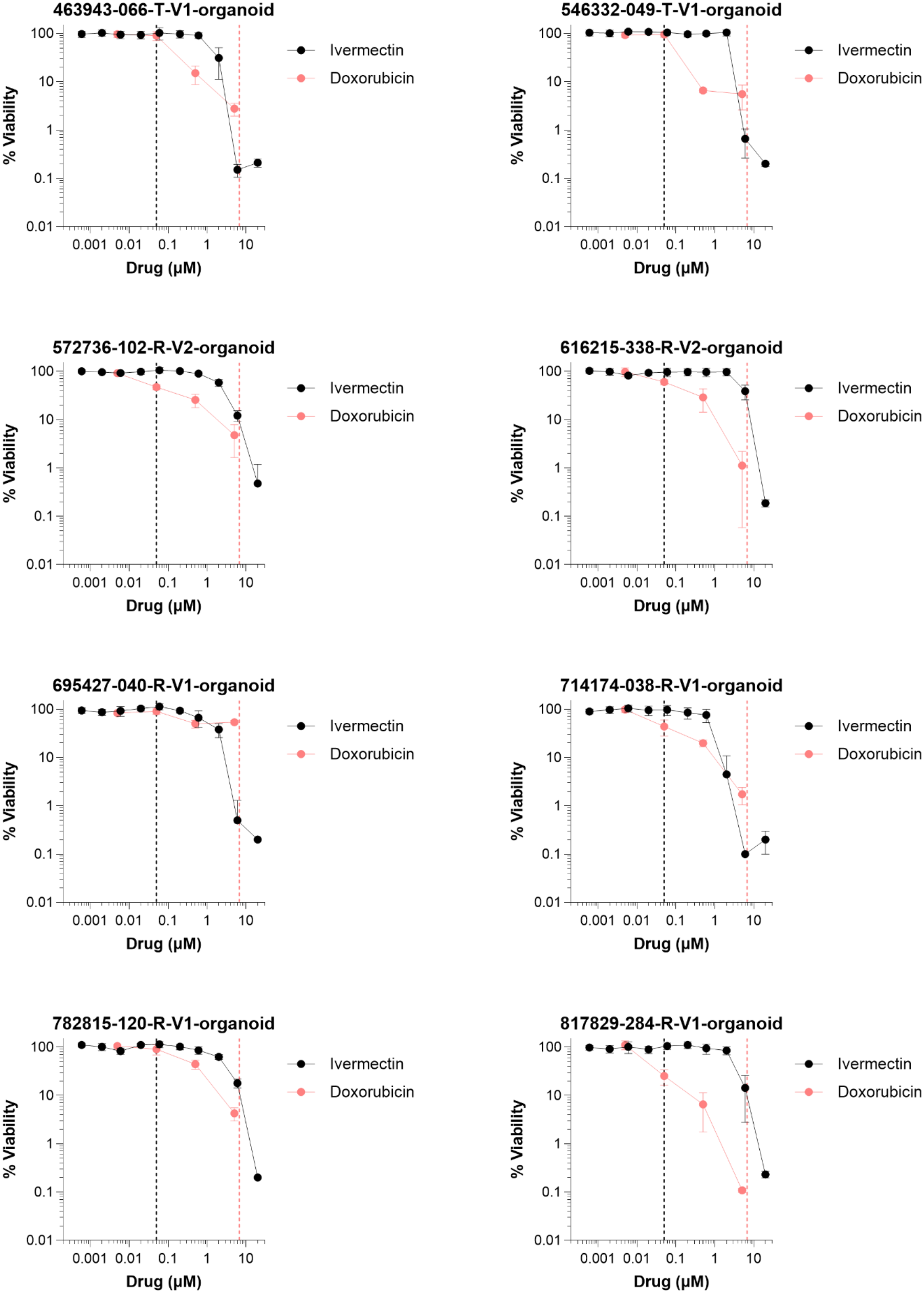
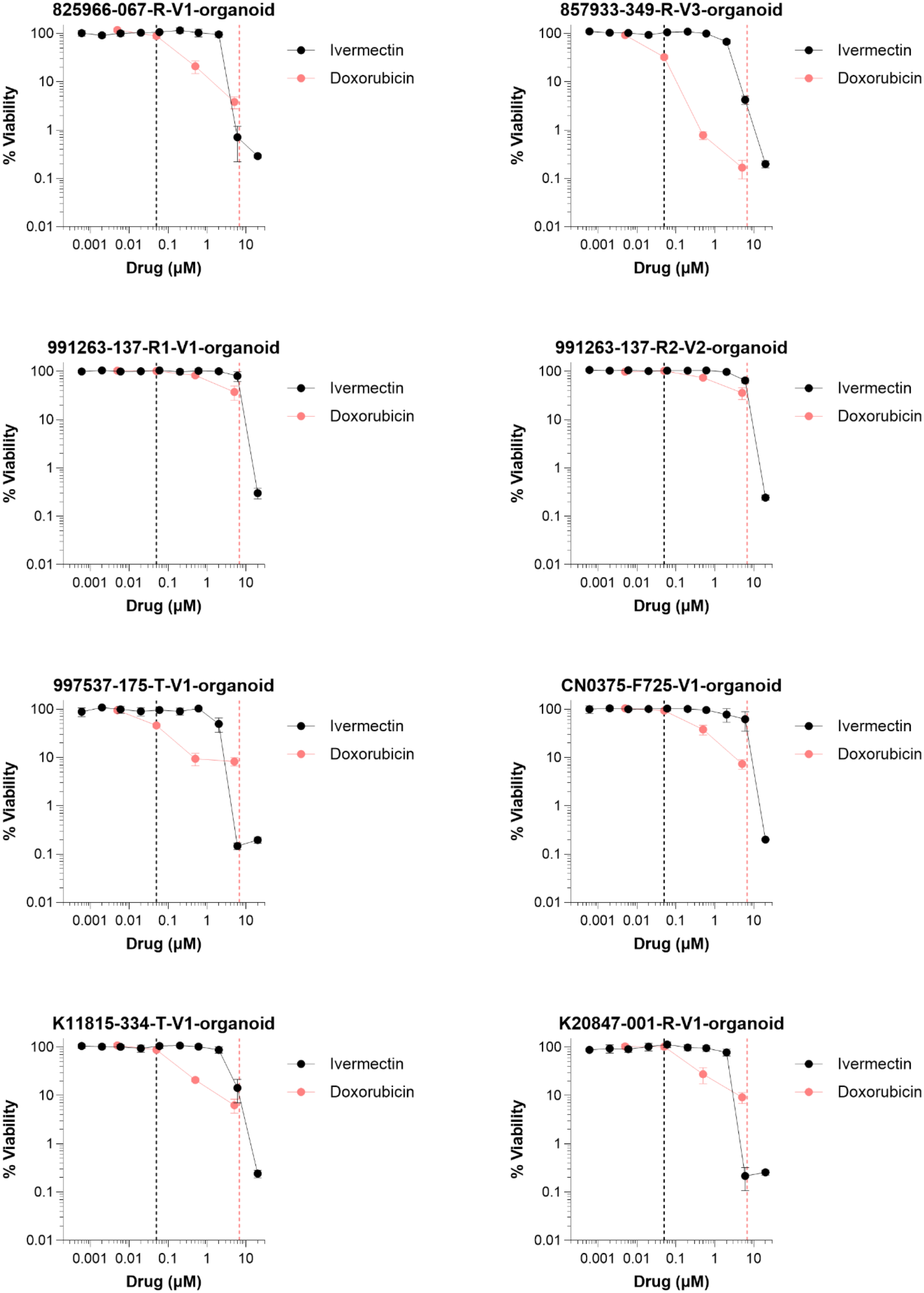
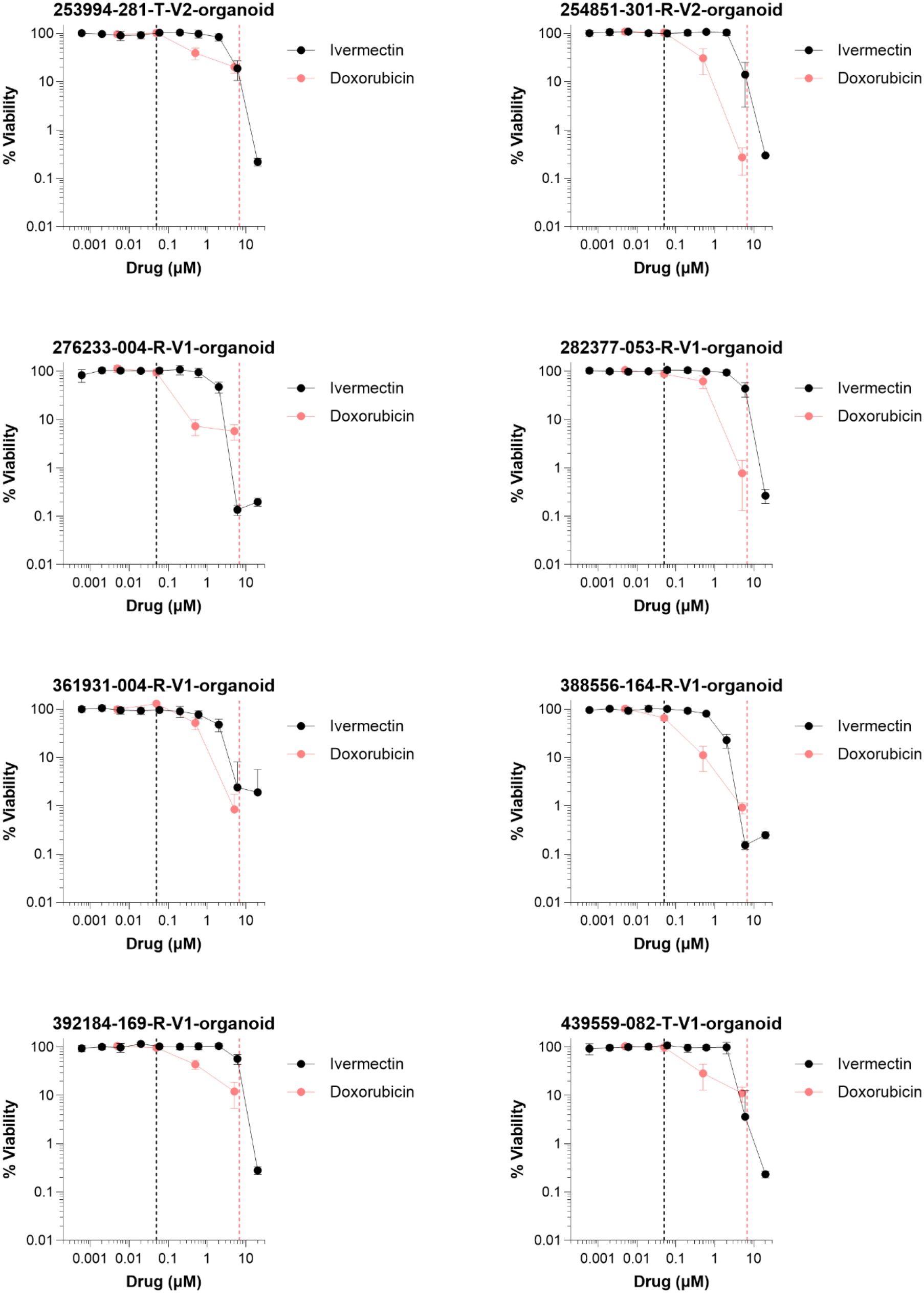
Graphs of each patient-derived colorectal organoid model showing sensitivity to ivermectin and the positive control doxorubicin. The clinical C_max_ value of each drug is indicated as a dashed vertical line to show the clinically effective range.

**Supplementary Figure S3.**
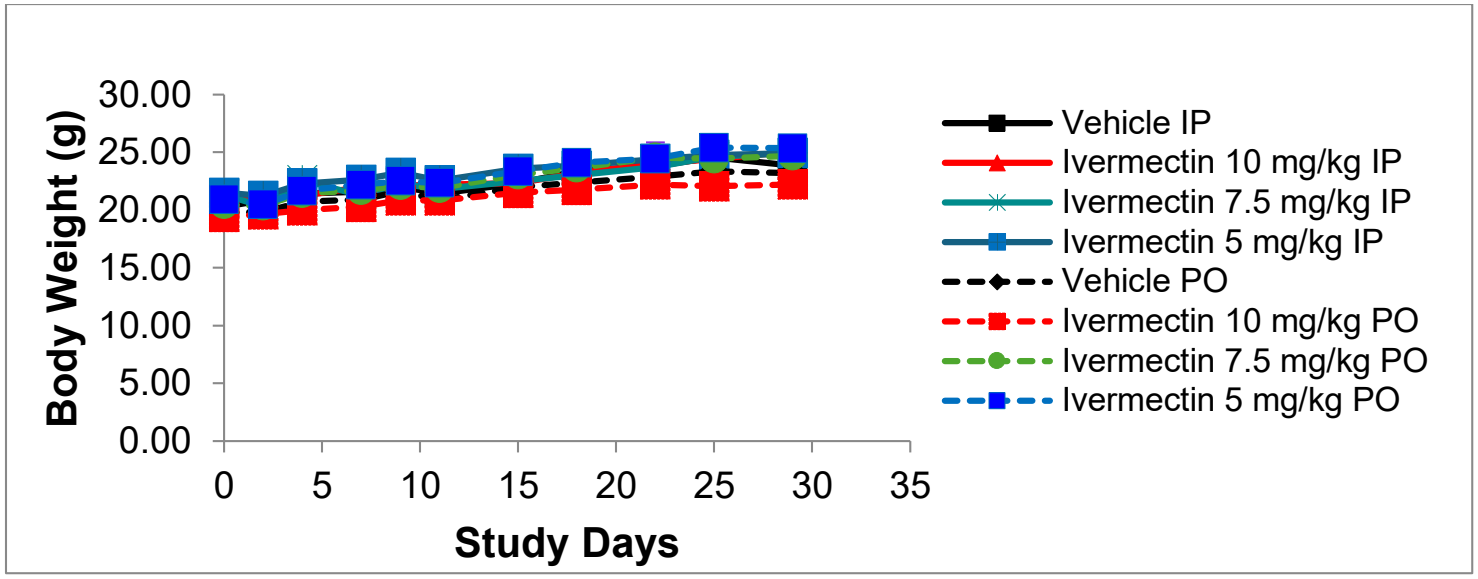
Mouse body weight changes from determination of the ivermectin maximum tolerated dose in NSG mice (*n*=3/group) after receiving 5, 7.5, or 10 mg/kg ivermectin via either oral or intraperitoneal administration for 5 days then a 2-day rest followed by another 5 days of dosing. Error bars represent standard error of the mean. Doses were selected based on unpublished BTB single-dose toxicity data (n=1) using untumored athymic nude mice administered an intraperitoneal dose of 400, 200, 100, 50, 25, and 12.5 mg/kg. Doses greater than 12.5 mg/kg were immediately fatal; the mouse administered 12.5 mg/kg survived for ∼2 weeks before showing signs of neurotoxicity and was humanely euthanized.

**Supplementary Figure S4.**
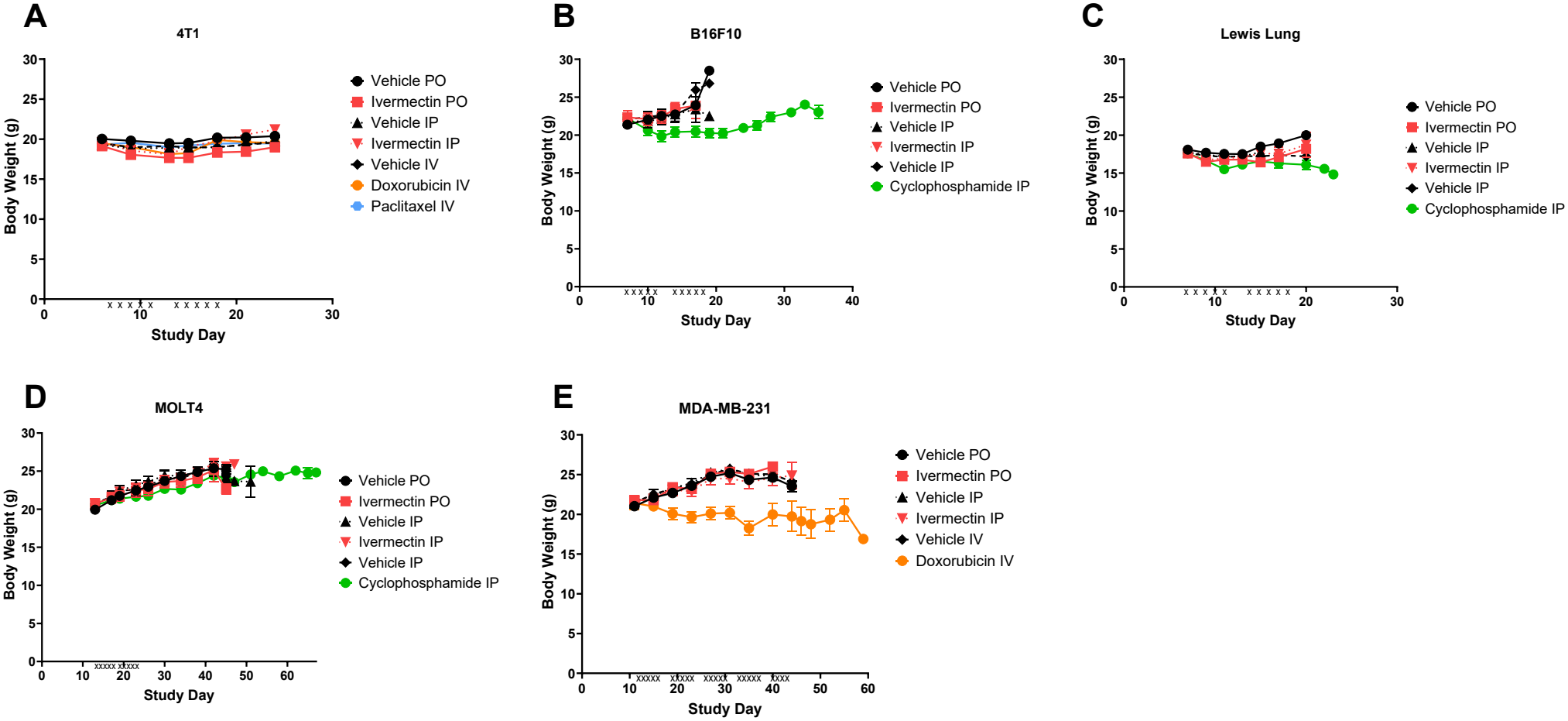
Mouse body weight changes from syngeneic and xenograft ivermectin efficacy studies following treatment with ivermectin in: (A) 4T1, (B) B16-F10, (C) Lewis Lung, (D) MOLT4, (E) MDA-MB-231 mouse models. Chemotherapy control drugs are indicated in the figure. Days of ivermectin dosing are indicated along the X-axis. *N* = 16 mice for the vehicle control groups, *N* = 8 mice for all other treatment groups. MDA-MB-231 dosing was extended to 5 weeks due to the slow tumor growth rate. Error bars represent standard error of the mean.

**Supplemental Figures S5.**
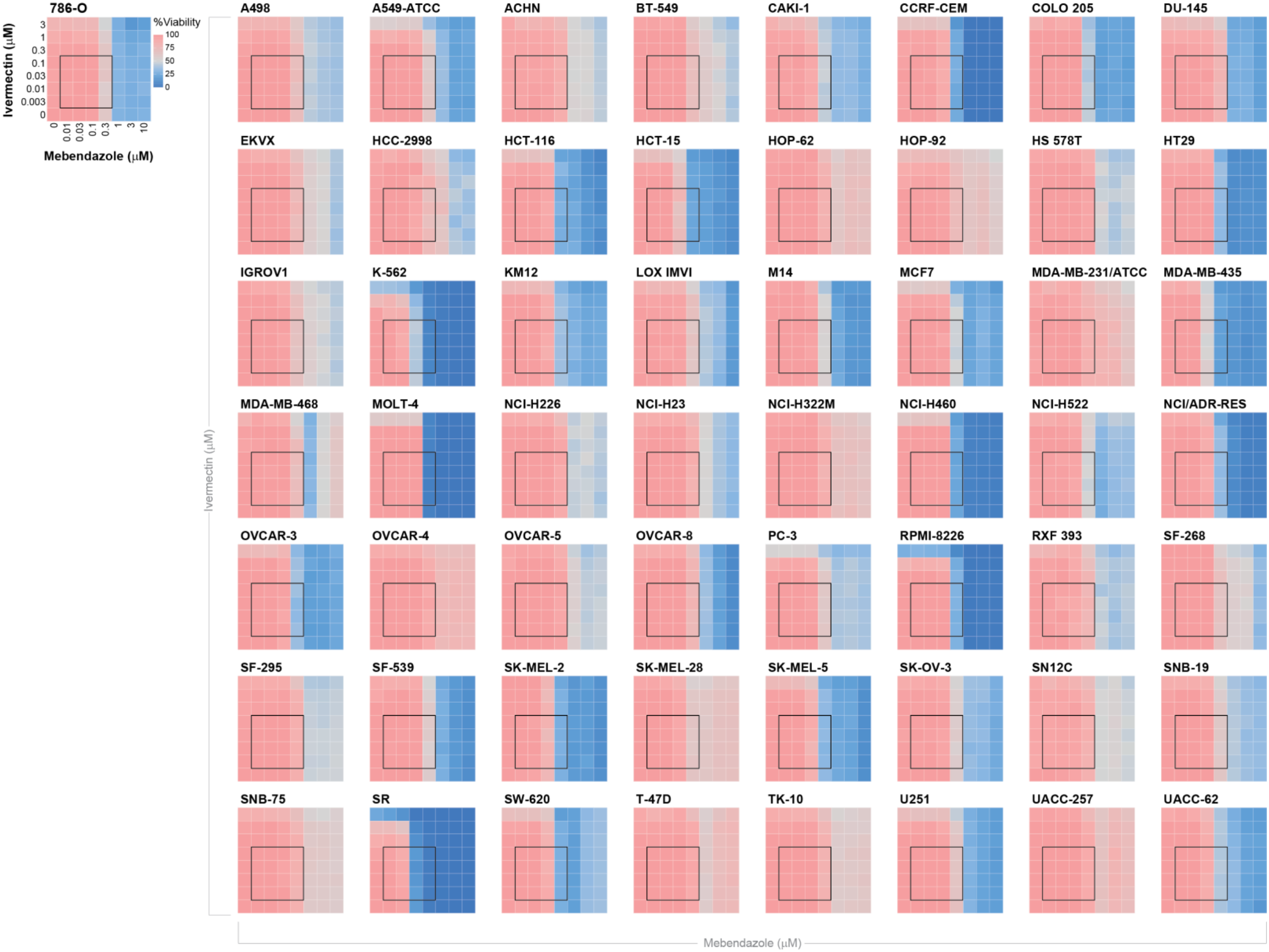
Ivermectin plus mebendazole response surfaces across the NCI-60 cell line panel. Percent viability is shown for ivermectin plus fenbendazole across 57 NCI-60 cell lines. Each heatmap plots ivermectin concentration on the y-axis and mebendazole or fenbendazole concentration on the x-axis; the fully annotated 786-O heatmap at *top left* defines the shared dose layout and color scale used for all remaining heatmaps. Black boxes encompass clinically relevant concentrations of ivermectin (≤0.1 µM) and mebendazole (≤0.3 µM).

**Supplemental Figures S6.**
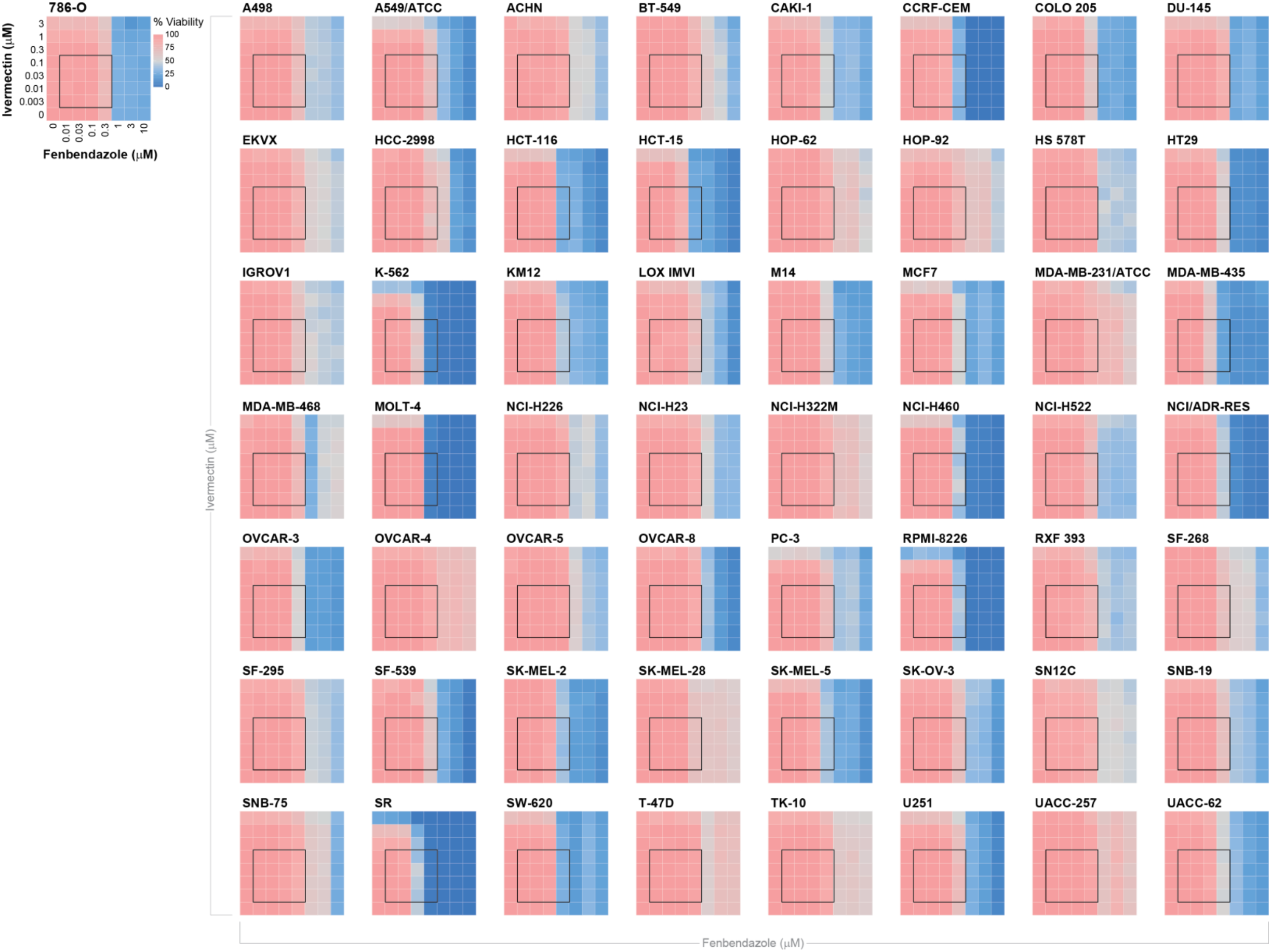
Ivermectin plus fenbendazole response surfaces across the NCI-60 cell line panel. Percent viability is shown for ivermectin plus fenbendazole across 57 NCI-60 cell lines. Each heatmap plots ivermectin concentration on the y-axis and mebendazole or fenbendazole concentration on the x-axis; the fully annotated 786-O heatmap at *top left* defines the shared dose layout and color scale used for all remaining heatmaps. Black boxes encompass clinically relevant concentrations of ivermectin (≤0.1 µM) and mebendazole (≤0.3 µM).

**Supplemental Table S1:** models used in the colorectal cancer organoid panel.

| **Organoid model** |  | **Culture media** | **Seeding density (No. organoids/well)** |
|---|---|---|---|
| Colon adenocarcinoma | 116655-072-R-V1-organoid | 6C/Colon 1B | 150 |
|  | 128783-104-T-V2-organoid | 6C/Colon 1B | 100 |
|  | 135848-042-T-V1-organoid | 6C/Colon 1B | 200 |
|  | 186277-243-T-V1-organoid | 6C/Colon 1B | 75 |
|  | 191243-178-R-V1-organoid | 6C/Colon 1B | 100 |
|  | 192522-019-R-V2-organoid | 6B/Colon 1A | 100 |
|  | 254851-301-R-V2-organoid | 6C/Colon 1B | 25 |
|  | 276233-004-R-V1-organoid | 6B/Colon 1A | 25 |
|  | 282377-053-R-V1-organoid | 6C/Colon 1B | 50 |
|  | 361931-004-R-V1-organoid | 6B/Colon 1A | 25 |
|  | 388556-164-R-V1-organoid | 6B/Colon 1A | 50 |
|  | 392184-169-R-V1-organoid | 6C/Colon 1B | 25 |
|  | 439559-082-T-V1-organoid | 6B/Colon 1A | 25 |
|  | 463943-066-T-V1-organoid | 6B/Colon 1A | 50 |
|  | 546332-049-T-V1-organoid | 6C/Colon 1B | 75 |
|  | 616215-338-R-V2-organoid | 6C/Colon 1B | 75 |
|  | 695427-040-R-V1-organoid | 6B/Colon 1A | 125 |
|  | 714174-038-R-V1-organoid | 6B/Colon 1A | 50 |
|  | 782815-120-R-V1-organoid | 6C/Colon 1B | 100 |
|  | 817829-284-R-V1-organoid | 6C/Colon 1B | 50 |
|  | 825966-067-R-V1-organoid | 6B/Colon 1A | 75 |
|  | 857933-349-R-V3-organoid | 6C/Colon 1B | 50 |
|  | 991263-137-R1-V1-organoid | 6C/Colon 1B | 50 |
|  | 991263-137-R2-V2-organoid | 6C/Colon 1B | 100 |
|  | 997537-175-T-V1-organoid | 6B/Colon 1A | 100 |
|  | K11815-334-T-V1-organoid | 6C/Colon 1B | 50 |
|  | K20847-001-R-V1 organoid | 6B/Colon 1A | 75 |
|  | CN0375-F725-V1-organoid | 6A | 50 |
| Rectal adenocarcinoma | 167148-078-R-V1-organoid | 6B/Colon 1A | 25 |
|  | 244465-170-R-V1-organoid | 6B/Colon 1A | 100 |
| Colorectal cancer | 253994-281-T-V2-organoid | 6C/Colon 1B | 50 |
|  | 572736-102-R-V2-organoid | 6C/Colon 1B | 75 |

#### Organoid culture media

**Media 6A:** Advanced DMEM/F-12, 10 mM HEPES, 1X GlutaMAX supplement, 0.1 mg/mL primocin, 50% L-WRN conditioned media, 1.25 mM N-Acetyl-L-cysteine, 10 mM nicotinamide, 1X B-27 supplement, 1X N-2 supplement, and 10 µM Y-27632 dihydrochloride. **Media 6B/Colon 1A** is equivalent to 6A media but lacks L-WRN conditioned media. **Media 6C/Colon 1B** includes all 6A media components, plus 50 ng/mL human EGF. The organoids were cultured in media without 10 µM Y-27632 dihydrochloride for at least two passages prior to the screen.

#### Catalog numbers for key culture reagents

Cultrex RGF BME Type 2 (Bio-Techne, Minneapolis, MN, cat. 3533-010-02), Advanced DMEM/F-12 (Thermo Fisher Scientific, Waltham, MA, cat. 12634028), HEPES (Thermo Fisher Scientific, cat. 15630080), GlutaMAX supplement (Thermo Fisher Scientific, cat. 35050061), primocin (InvivoGen, San Diego, CA, cat. ant-pm-2), L-WRN conditioned media (ATCC, Manassas, VA, cat. CRL-3276), N-Acetyl-L-cysteine (Sigma-Aldrich, St. Louis, MO, cat. A9165), nicotinamide (Sigma-Aldrich, cat. N0636), B-27 supplement (Thermo Fisher Scientific, cat. 17504044), N-2 supplement (Thermo Fisher Scientific, cat. 17502048), EGF (Thermo Fisher Scientific, cat. PHG0311), Y-27632 dihydrochloride (Tocris Bioscience, Bristol, United Kingdom, cat. 1254), Dispase II (Thermo Fisher Scientific, cat. 17105041), TrypLE express (Thermo Fisher Scientific, cat. 12605010), Cell Strainer 150 µm filter units (pluriSelect Life Science, cat. 43-50150-03), RPMI 1640 medium (Thermo Fisher Scientific, cat. 21870100), defined fetal bovine serum (Hyclone Laboratories Inc., Logan, UT, cat. SH30070.03), L-glutamine (Cytiva, Marlborough, MA, cat. SH30034.01), 384-well black/clear, flat-bottom, cell-repellent surface microplates (Greiner Bio-One, Kremsmünster, Austria, cat. 781976), 384-well white flat bottom polystyrene TC-treated microplates (Greiner Bio-One, cat. 781080), 384-well polypropylene microtiter plates (Beckman Coulter Life Sciences, Indianapolis, IN, cat. 001-14615), CellTiter-Glo 3D (Promega Corporation, Madison, WI, cat. G9683), and CellTiter-Glo 2.0 (Promega Corporation, cat. G9243)

**Supplemental Table S2** (growth metrics for mouse studies) are in a separate Excel file.

**Supplemental Table S3:** Single and repeat dose mean ivermectin plasma concentrations. *Predose samples were unevaluable due to contamination at time of collection and processing.

| **Single dose IP** |  |  |  |  |  |
| **Time (hr)** | **Mean plasma µM** | **SD** | **SE** |  | **AUC (µM\*hr)** |
|---|---|---|---|---|---|
| 0 | 0 | **-** | - |  |  |
| 0.5 | 0.93 | 0.31 | 0.18 |  | 0.23 |
| 1 | 1.22 | 1.59 | 0.92 |  | 0.54 |
| 2 | 1.60 | 0.07 | 0.04 |  | 1.41 |
| 4 | 3.10 | 1.12 | 0.65 |  | 4.70 |
| 7 | 0.91 | 0.14 | 0.08 |  | 6.01 |
| 16 | 0.38 | 0.17 | 0.10 |  | 5.81 |
| 24 | 0.15 | 0.06 | 0.03 |  | 2.12 |
| 48 | 0.11 | 0.10 | 0.06 |  | 3.13 |
|  |  |  |  | Sum (AUC)<sub>0-48</sub> | 23.95 |
| **Single dose PO** |  |  |  |  |  |
| **Time (hr)** | **Mean plasma µM** | **SD** | **SE** |  | **AUC (µM\*hr)** |
| 0 | 0 | - | - |  |  |
| 0.5 | 0.63 | 0.41 | 0.24 |  | 0.16 |
| 1 | 1.47 | 0.99 | 0.57 |  | 0.52 |
| 2 | 0.76 | 0.17 | 0.10 |  | 1.12 |
| 4 | 0.50 | 0.09 | 0.05 |  | 1.26 |
| 7 | 1.53 | 1.17 | 0.67 |  | 3.04 |
| 16 | 0.55 | 0.09 | 0.05 |  | 9.32 |
| 24 | 0.13 | 0.04 | 0.02 |  | 2.71 |
| 48 | 0.02 | 0.01 | 0.01 |  | 1.78 |
|  |  |  |  | Sum (AUC)<sub>0-48</sub> | 19.92 |
|  | **Repeat dose PO** |  | **Repeat dose IP** |  |  |
| **Time (hr)** | **Mean plasma µM** | **SD** | **Mean plasma µM** | **SD** |  |
| **0** | 0 | - | N/A* | N/A* |  |
| **4** | 0.578 | 0.112 | 1.079 | 0.632 |  |
| **48** | 0.453 | 0.091 | 0.361 | 0.082 |  |
| **96** | 0.302 | 0.110 | 0.452 | 0.113 |  |

## MDA-MB-231 (BTB study KMRC-30-0-8B)

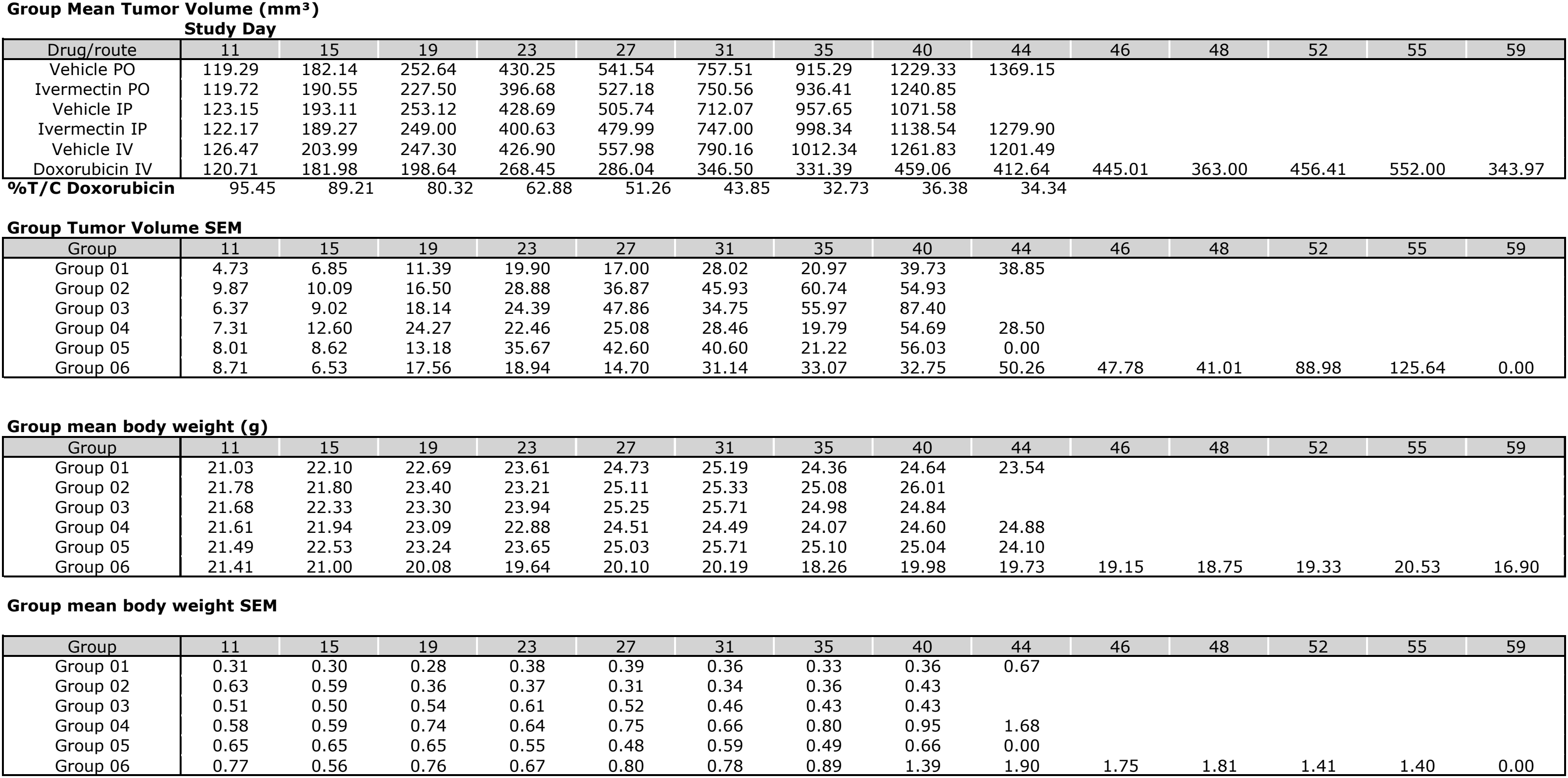

## MOLT4 (BTB Study BDR2-4-0-8B)

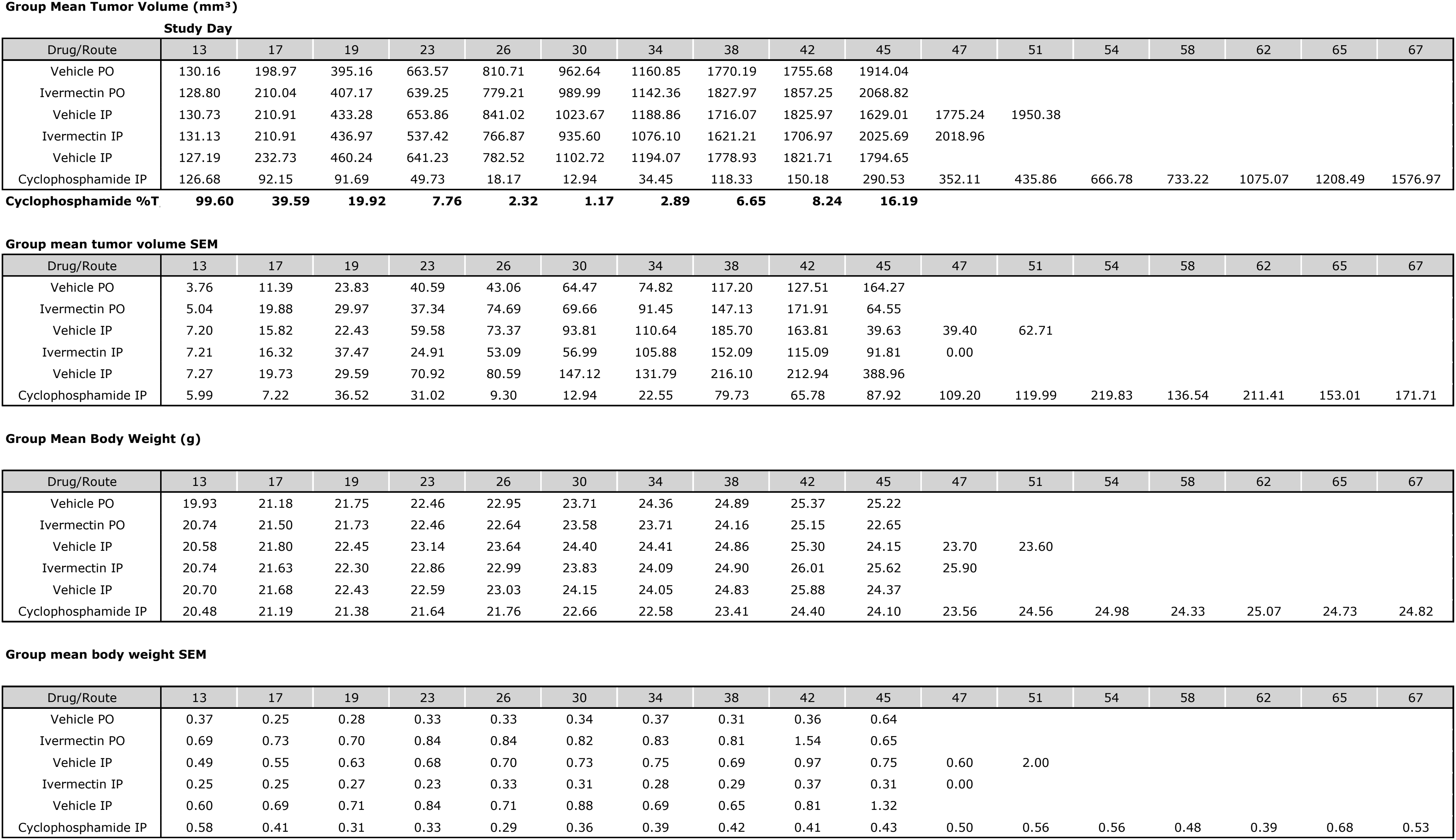

| **Group Mean Tumor Volume (mm<sup>3</sup>)** |  |  |  |  |  |  |  |  |  |  |  |  |  |  |  |  |  |
|  | **Study Day** |  |  |  |  |  |  |  |  |  |  |  |  |  |  |  |  |
| Drug/Route | 13 | 17 | 19 | 23 | 26 | 30 | 34 | 38 | 42 | 45 | 47 | 51 | 54 | 58 | 62 | 65 | 67 |
|---|---|---|---|---|---|---|---|---|---|---|---|---|---|---|---|---|---|
| Vehicle PO | 130.16 | 198.97 | 395.16 | 663.57 | 810.71 | 962.64 | 1160.85 | 1770.19 | 1755.68 | 1914.04 |  |  |  |  |  |  |  |
| Ivermectin PO | 128.80 | 210.04 | 407.17 | 639.25 | 779.21 | 989.99 | 1142.36 | 1827.97 | 1857.25 | 2068.82 |  |  |  |  |  |  |  |
| Vehicle IP | 130.73 | 210.91 | 433.28 | 653.86 | 841.02 | 1023.67 | 1188.86 | 1716.07 | 1825.97 | 1629.01 | 1775.24 | 1950.38 |  |  |  |  |  |
| Ivermectin IP | 131.13 | 210.91 | 436.97 | 537.42 | 766.87 | 935.60 | 1076.10 | 1621.21 | 1706.97 | 2025.69 | 2018.96 |  |  |  |  |  |  |
| Vehicle IP | 127.19 | 232.73 | 460.24 | 641.23 | 782.52 | 1102.72 | 1194.07 | 1778.93 | 1821.71 | 1794.65 |  |  |  |  |  |  |  |
| Cyclophosphamide IP | 126.68 | 92.15 | 91.69 | 49.73 | 18.17 | 12.94 | 34.45 | 118.33 | 150.18 | 290.53 | 352.11 | 435.86 | 666.78 | 733.22 | 1075.07 | 1208.49 | 1576.97 |
| **Cyclophosphamide %T**[illegible] | **99.60** | **39.59** | **19.92** | **7.76** | **2.32** | **1.17** | **2.89** | **6.65** | **8.24** | **16.19** |  |  |  |  |  |  |  |
| **Group mean tumor volume SEM** |  |  |  |  |  |  |  |  |  |  |  |  |  |  |  |  |  |
| Drug/Route | 13 | 17 | 19 | 23 | 26 | 30 | 34 | 38 | 42 | 45 | 47 | 51 | 54 | 58 | 62 | 65 | 67 |
| Vehicle PO | 3.76 | 11.39 | 23.83 | 40.59 | 43.06 | 64.47 | 74.82 | 117.20 | 127.51 | 164.27 |  |  |  |  |  |  |  |
| Ivermectin PO | 5.04 | 19.88 | 29.97 | 37.34 | 74.69 | 69.66 | 91.45 | 147.13 | 171.91 | 64.55 |  |  |  |  |  |  |  |
| Vehicle IP | 7.20 | 15.82 | 22.43 | 59.58 | 73.37 | 93.81 | 110.64 | 185.70 | 163.81 | 39.63 | 39.40 | 62.71 |  |  |  |  |  |
| Ivermectin IP | 7.21 | 16.32 | 37.47 | 24.91 | 53.09 | 56.99 | 105.88 | 152.09 | 115.09 | 91.81 | 0.00 |  |  |  |  |  |  |
| Vehicle IP | 7.27 | 19.73 | 29.59 | 70.92 | 80.59 | 147.12 | 131.79 | 216.10 | 212.94 | 388.96 |  |  |  |  |  |  |  |
| Cyclophosphamide IP | 5.99 | 7.22 | 36.52 | 31.02 | 9.30 | 12.94 | 22.55 | 79.73 | 65.78 | 87.92 | 109.20 | 119.99 | 219.83 | 136.54 | 211.41 | 153.01 | 171.71 |
| **Group Mean Body Weight (g)** |  |  |  |  |  |  |  |  |  |  |  |  |  |  |  |  |  |
| Drug/Route | 13 | 17 | 19 | 23 | 26 | 30 | 34 | 38 | 42 | 45 | 47 | 51 | 54 | 58 | 62 | 65 | 67 |
| Vehicle PO | 19.93 | 21.18 | 21.75 | 22.46 | 22.95 | 23.71 | 24.36 | 24.89 | 25.37 | 25.22 |  |  |  |  |  |  |  |
| Ivermectin PO | 20.74 | 21.50 | 21.73 | 22.46 | 22.64 | 23.58 | 23.71 | 24.16 | 25.15 | 22.65 |  |  |  |  |  |  |  |
| Vehicle IP | 20.58 | 21.80 | 22.45 | 23.14 | 23.64 | 24.40 | 24.41 | 24.86 | 25.30 | 24.15 | 23.70 | 23.60 |  |  |  |  |  |
| Ivermectin IP | 20.74 | 21.63 | 22.30 | 22.86 | 22.99 | 23.83 | 24.09 | 24.90 | 26.01 | 25.62 | 25.90 |  |  |  |  |  |  |
| Vehicle IP | 20.70 | 21.68 | 22.43 | 22.59 | 23.03 | 24.15 | 24.05 | 24.83 | 25.88 | 24.37 |  |  |  |  |  |  |  |
| Cyclophosphamide IP | 20.48 | 21.19 | 21.38 | 21.64 | 21.76 | 22.66 | 22.58 | 23.41 | 24.40 | 24.10 | 23.56 | 24.56 | 24.98 | 24.33 | 25.07 | 24.73 | 24.82 |
| **Group mean body weight SEM** |  |  |  |  |  |  |  |  |  |  |  |  |  |  |  |  |  |
| Drug/Route | 13 | 17 | 19 | 23 | 26 | 30 | 34 | 38 | 42 | 45 | 47 | 51 | 54 | 58 | 62 | 65 | 67 |
| Vehicle PO | 0.37 | 0.25 | 0.28 | 0.33 | 0.33 | 0.34 | 0.37 | 0.31 | 0.36 | 0.64 |  |  |  |  |  |  |  |
| Ivermectin PO | 0.69 | 0.73 | 0.70 | 0.84 | 0.84 | 0.82 | 0.83 | 0.81 | 1.54 | 0.65 |  |  |  |  |  |  |  |
| Vehicle IP | 0.49 | 0.55 | 0.63 | 0.68 | 0.70 | 0.73 | 0.75 | 0.69 | 0.97 | 0.75 | 0.60 | 2.00 |  |  |  |  |  |
| Ivermectin IP | 0.25 | 0.25 | 0.27 | 0.23 | 0.33 | 0.31 | 0.28 | 0.29 | 0.37 | 0.31 | 0.00 |  |  |  |  |  |  |
| Vehicle IP | 0.60 | 0.69 | 0.71 | 0.84 | 0.71 | 0.88 | 0.69 | 0.65 | 0.81 | 1.32 |  |  |  |  |  |  |  |
| Cyclophosphamide IP | 0.58 | 0.41 | 0.31 | 0.33 | 0.29 | 0.36 | 0.39 | 0.42 | 0.41 | 0.43 | 0.50 | 0.56 | 0.56 | 0.48 | 0.39 | 0.68 | 0.53 |

## Lewis Lung (BTB study AGSR2-2-0-8B)

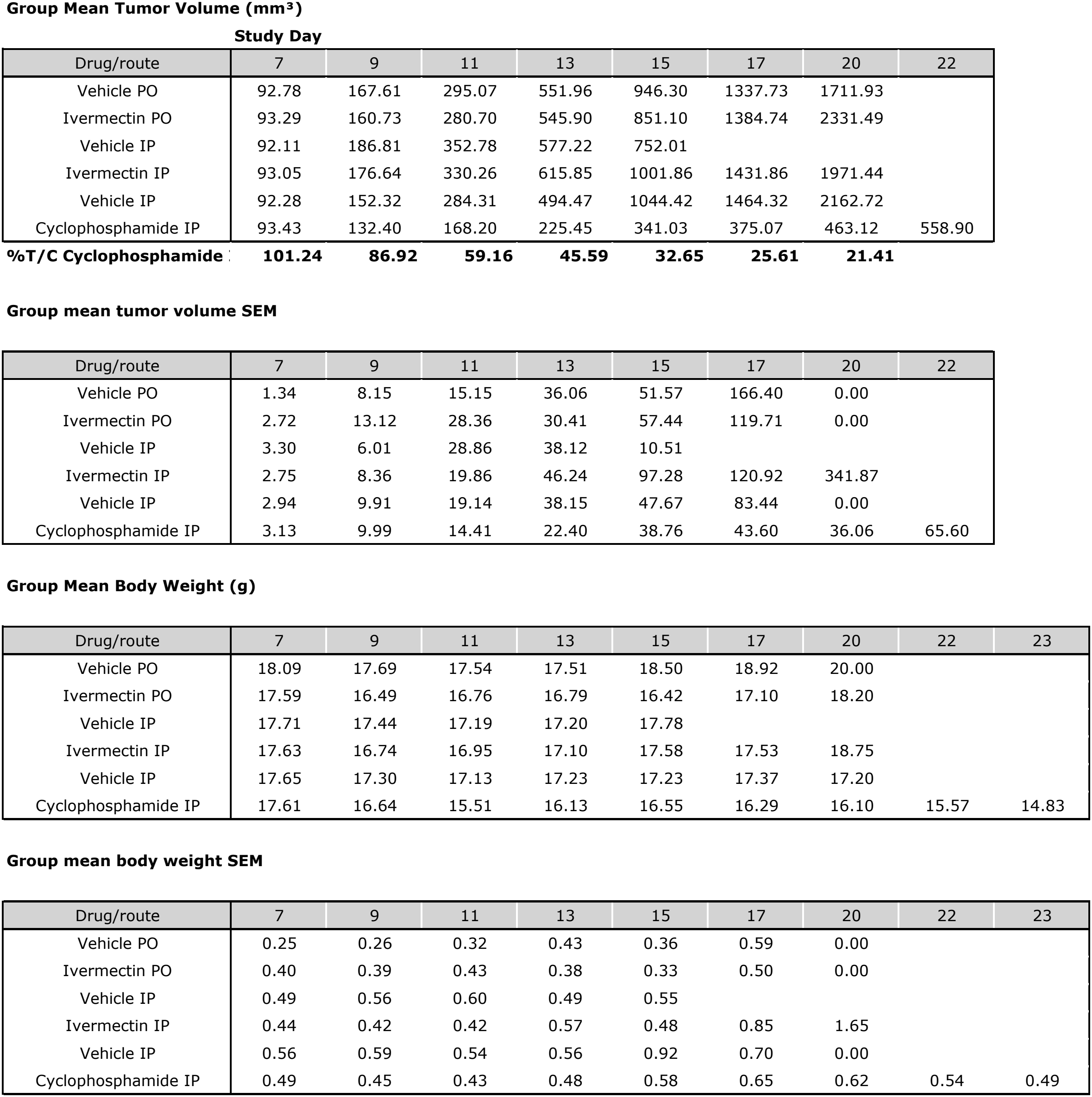

| **Group Mean Tumor Volume (mm<sup>3</sup>)** |  |  |  |  |  |  |  |  |  |
|  | **Study Day** |  |  |  |  |  |  |  |  |
| Drug/route | 7 | 9 | 11 | 13 | 15 | 17 | 20 | 22 |  |
|---|---|---|---|---|---|---|---|---|---|
| Vehicle PO | 92.78 | 167.61 | 295.07 | 551.96 | 946.30 | 1337.73 | 1711.93 |  |  |
| Ivermectin PO | 93.29 | 160.73 | 280.70 | 545.90 | 851.10 | 1384.74 | 2331.49 |  |  |
| Vehicle IP | 92.11 | 186.81 | 352.78 | 577.22 | 752.01 |  |  |  |  |
| Ivermectin IP | 93.05 | 176.64 | 330.26 | 615.85 | 1001.86 | 1431.86 | 1971.44 |  |  |
| Vehicle IP | 92.28 | 152.32 | 284.31 | 494.47 | 1044.42 | 1464.32 | 2162.72 |  |  |
| Cyclophosphamide IP | 93.43 | 132.40 | 168.20 | 225.45 | 341.03 | 375.07 | 463.12 | 558.90 |  |
| **%T/C Cyclophosphamide [illegible]** | **101.24** | **86.92** | **59.16** | **45.59** | **32.65** | **25.61** | **21.41** |  |  |
| **Group mean tumor volume SEM** |  |  |  |  |  |  |  |  |  |
| Drug/route | 7 | 9 | 11 | 13 | 15 | 17 | 20 | 22 |  |
| Vehicle PO | 1.34 | 8.15 | 15.15 | 36.06 | 51.57 | 166.40 | 0.00 |  |  |
| Ivermectin PO | 2.72 | 13.12 | 28.36 | 30.41 | 57.44 | 119.71 | 0.00 |  |  |
| Vehicle IP | 3.30 | 6.01 | 28.86 | 38.12 | 10.51 |  |  |  |  |
| Ivermectin IP | 2.75 | 8.36 | 19.86 | 46.24 | 97.28 | 120.92 | 341.87 |  |  |
| Vehicle IP | 2.94 | 9.91 | 19.14 | 38.15 | 47.67 | 83.44 | 0.00 |  |  |
| Cyclophosphamide IP | 3.13 | 9.99 | 14.41 | 22.40 | 38.76 | 43.60 | 36.06 | 65.60 |  |
| **Group Mean Body Weight (g)** |  |  |  |  |  |  |  |  |  |
| Drug/route | 7 | 9 | 11 | 13 | 15 | 17 | 20 | 22 | 23 |
| Vehicle PO | 18.09 | 17.69 | 17.54 | 17.51 | 18.50 | 18.92 | 20.00 |  |  |
| Ivermectin PO | 17.59 | 16.49 | 16.76 | 16.79 | 16.42 | 17.10 | 18.20 |  |  |
| Vehicle IP | 17.71 | 17.44 | 17.19 | 17.20 | 17.78 |  |  |  |  |
| Ivermectin IP | 17.63 | 16.74 | 16.95 | 17.10 | 17.58 | 17.53 | 18.75 |  |  |
| Vehicle IP | 17.65 | 17.30 | 17.13 | 17.23 | 17.23 | 17.37 | 17.20 |  |  |
| Cyclophosphamide IP | 17.61 | 16.64 | 15.51 | 16.13 | 16.55 | 16.29 | 16.10 | 15.57 | 14.83 |
| **Group mean body weight SEM** |  |  |  |  |  |  |  |  |  |
| Drug/route | 7 | 9 | 11 | 13 | 15 | 17 | 20 | 22 | 23 |
| Vehicle PO | 0.25 | 0.26 | 0.32 | 0.43 | 0.36 | 0.59 | 0.00 |  |  |
| Ivermectin PO | 0.40 | 0.39 | 0.43 | 0.38 | 0.33 | 0.50 | 0.00 |  |  |
| Vehicle IP | 0.49 | 0.56 | 0.60 | 0.49 | 0.55 |  |  |  |  |
| Ivermectin IP | 0.44 | 0.42 | 0.42 | 0.57 | 0.48 | 0.85 | 1.65 |  |  |
| Vehicle IP | 0.56 | 0.59 | 0.54 | 0.56 | 0.92 | 0.70 | 0.00 |  |  |
| Cyclophosphamide IP | 0.49 | 0.45 | 0.43 | 0.48 | 0.58 | 0.65 | 0.62 | 0.54 | 0.49 |

## 4T1 (BTB study AFKRC-3-0-8B)

| **Group Mean Tumor Volume (mm<sup>3</sup>)** |  |  |  |  |  |  |  |
| Drug/route | 6 | 9 | 13 | 15 | 18 | 21 | 24 |
|---|---|---|---|---|---|---|---|
| Vehicle PO | 137.12 | 330.29 | 569.22 | 660.88 | 822.97 | 982.74 | 1292.02 |
| Ivermectin PO | 138.79 | 282.24 | 517.08 | 552.04 | 725.49 | 926.86 | 1270.74 |
| Vehicle IP | 141.92 | 303.35 | 530.78 | 545.03 | 756.46 | 1039.63 | 1481.34 |
| Ivermectin IP | 140.31 | 313.15 | 524.17 | 695.40 | 807.25 | 1222.69 | 1586.13 |
| Vehicle IV | 135.57 | 338.79 | 567.32 | 670.68 | 766.43 | 1070.39 | 1528.07 |
| Doxorubicin IV | 134.68 | 301.95 | 418.46 | 491.07 | 680.35 | 949.42 | 1184.44 |
| Paclitaxel IV | 134.52 | 259.65 | 469.08 | 541.01 | 644.46 | 924.43 | 1272.01 |
| **Doxorubicin %T/C** | **99.34** | **89.13** | **73.76** | **73.22** | **88.77** | **88.70** | **77.51** |
| **Paclitaxel %T/C** | **99.22** | **76.64** | **82.68** | **80.67** | **84.09** | **86.36** | **83.24** |
| **Group mean tumor volume SEM** |  |  |  |  |  |  |  |
| Drug/route | 6 | 9 | 13 | 15 | 18 | 21 | 24 |
| Vehicle PO | 4.80 | 25.12 | 20.66 | 30.71 | 29.22 | 42.65 | 51.19 |
| Ivermectin PO | 10.02 | 21.21 | 46.04 | 37.10 | 49.06 | 30.34 | 54.28 |
| Vehicle IP | 11.03 | 35.10 | 49.98 | 57.24 | 74.89 | 67.40 | 201.21 |
| Ivermectin IP | 7.99 | 13.09 | 41.39 | 40.02 | 39.61 | 45.85 | 136.26 |
| Vehicle IV | 9.85 | 33.64 | 46.45 | 68.55 | 88.53 | 136.80 | 242.92 |
| Doxorubicin IV | 10.16 | 19.59 | 44.22 | 55.66 | 49.87 | 79.51 | 131.38 |
| Paclitaxel IV | 9.74 | 18.47 | 32.32 | 29.69 | 38.15 | 69.76 | 97.78 |
| **Group Mean Body Weight (g)** |  |  |  |  |  |  |  |
| Drug/route | 6 | 9 | 13 | 15 | 18 | 21 | 24 |
| Vehicle PO | 20.02 | 19.79 | 19.46 | 19.51 | 20.18 | 20.22 | 20.38 |
| Ivermectin PO | 19.13 | 18.05 | 17.66 | 17.66 | 18.33 | 18.44 | 18.99 |
| Vehicle IP | 19.33 | 18.83 | 18.90 | 18.94 | 19.01 | 19.29 | 19.78 |
| Ivermectin IP | 19.61 | 18.56 | 18.09 | 19.08 | 19.75 | 20.57 | 21.20 |
| Vehicle IV | 19.48 | 18.98 | 19.13 | 18.96 | 18.98 | 19.32 | 19.58 |
| Doxorubicin IV | 19.49 | 19.01 | 18.14 | 18.24 | 19.90 | 19.63 | 19.52 |
| Paclitaxel IV | 19.31 | 19.54 | 18.99 | 19.20 | 19.43 | 19.50 | 19.44 |
| **Group mean body weight SEM** |  |  |  |  |  |  |  |
| Drug/route | 6 | 9 | 13 | 15 | 18 | 21 | 24 |
| Vehicle PO | 0.34 | 0.35 | 0.39 | 0.36 | 0.44 | 0.48 | 0.50 |
| Ivermectin PO | 0.47 | 0.38 | 0.35 | 0.32 | 0.27 | 0.28 | 0.33 |
| Vehicle IP | 0.48 | 0.47 | 0.44 | 0.50 | 0.48 | 0.50 | 0.67 |
| Ivermectin IP | 0.58 | 0.66 | 0.74 | 0.45 | 0.49 | 0.58 | 0.60 |
| Vehicle IV | 0.42 | 0.37 | 0.44 | 0.46 | 0.50 | 0.63 | 0.72 |
| Doxorubicin IV | 0.42 | 0.42 | 0.68 | 0.72 | 0.49 | 0.49 | 0.55 |
| Paclitaxel IV | 0.35 | 0.47 | 0.63 | 0.45 | 0.56 | 0.53 | 0.51 |

## B16-F10 (BTB study B2R2-62-0-8B)

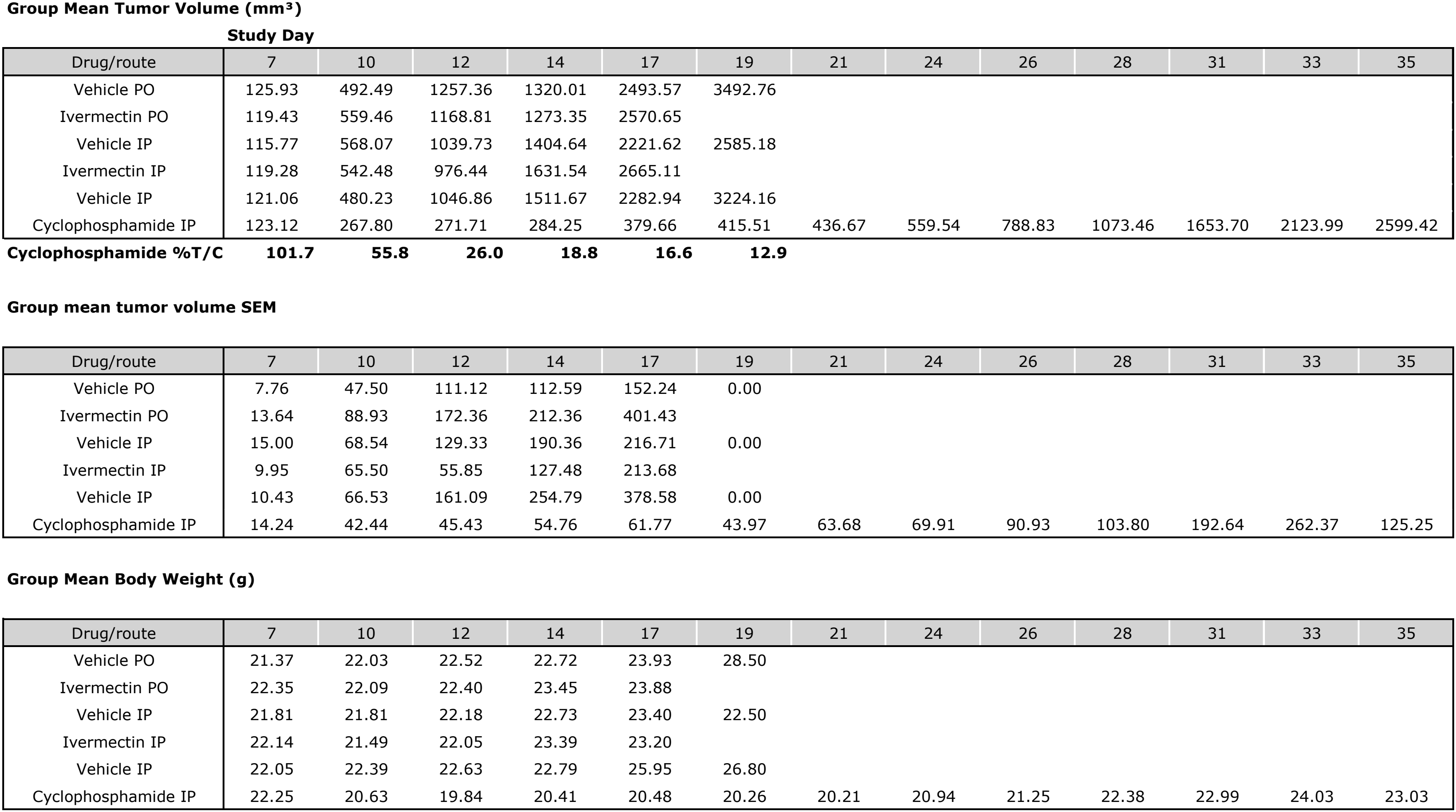
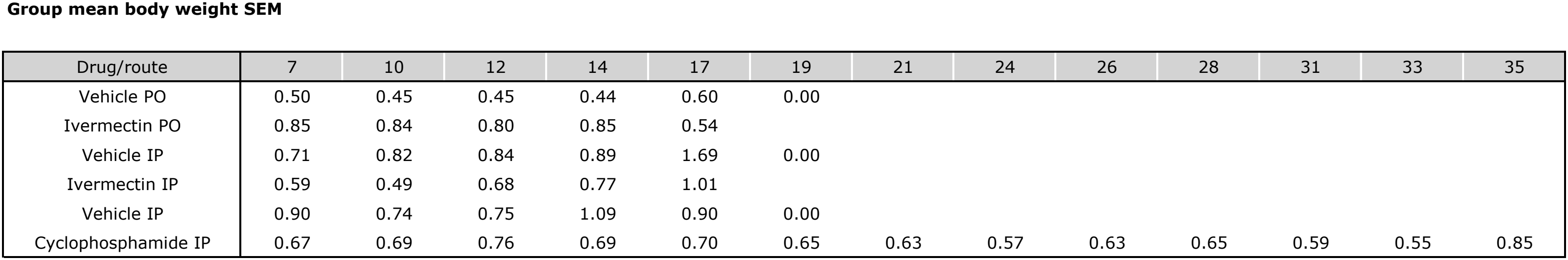

| **Group Mean Tumor Volume (mm<sup>3</sup>)** |  |  |  |  |  |  |  |  |  |  |  |  |  |
|  | **Study Day** |  |  |  |  |  |  |  |  |  |  |  |  |
| Drug/route | 7 | 10 | 12 | 14 | 17 | 19 | 21 | 24 | 26 | 28 | 31 | 33 | 35 |
|---|---|---|---|---|---|---|---|---|---|---|---|---|---|
| Vehicle PO | 125.93 | 492.49 | 1257.36 | 1320.01 | 2493.57 | 3492.76 |  |  |  |  |  |  |  |
| Ivermectin PO | 119.43 | 559.46 | 1168.81 | 1273.35 | 2570.65 |  |  |  |  |  |  |  |  |
| Vehicle IP | 115.77 | 568.07 | 1039.73 | 1404.64 | 2221.62 | 2585.18 |  |  |  |  |  |  |  |
| Ivermectin IP | 119.28 | 542.48 | 976.44 | 1631.54 | 2665.11 |  |  |  |  |  |  |  |  |
| Vehicle IP | 121.06 | 480.23 | 1046.86 | 1511.67 | 2282.94 | 3224.16 |  |  |  |  |  |  |  |
| Cyclophosphamide IP | 123.12 | 267.80 | 271.71 | 284.25 | 379.66 | 415.51 | 436.67 | 559.54 | 788.83 | 1073.46 | 1653.70 | 2123.99 | 2599.42 |
| **Cyclophosphamide %T/C** | **101.7** | **55.8** | **26.0** | **18.8** | **16.6** | **12.9** |  |  |  |  |  |  |  |
| **Group mean tumor volume SEM** |  |  |  |  |  |  |  |  |  |  |  |  |  |
| Drug/route | 7 | 10 | 12 | 14 | 17 | 19 | 21 | 24 | 26 | 28 | 31 | 33 | 35 |
| Vehicle PO | 7.76 | 47.50 | 111.12 | 112.59 | 152.24 | 0.00 |  |  |  |  |  |  |  |
| Ivermectin PO | 13.64 | 88.93 | 172.36 | 212.36 | 401.43 |  |  |  |  |  |  |  |  |
| Vehicle IP | 15.00 | 68.54 | 129.33 | 190.36 | 216.71 | 0.00 |  |  |  |  |  |  |  |
| Ivermectin IP | 9.95 | 65.50 | 55.85 | 127.48 | 213.68 |  |  |  |  |  |  |  |  |
| Vehicle IP | 10.43 | 66.53 | 161.09 | 254.79 | 378.58 | 0.00 |  |  |  |  |  |  |  |
| Cyclophosphamide IP | 14.24 | 42.44 | 45.43 | 54.76 | 61.77 | 43.97 | 63.68 | 69.91 | 90.93 | 103.80 | 192.64 | 262.37 | 125.25 |
| **Group Mean Body Weight (g)** |  |  |  |  |  |  |  |  |  |  |  |  |  |
| Drug/route | 7 | 10 | 12 | 14 | 17 | 19 | 21 | 24 | 26 | 28 | 31 | 33 | 35 |
| Vehicle PO | 21.37 | 22.03 | 22.52 | 22.72 | 23.93 | 28.50 |  |  |  |  |  |  |  |
| Ivermectin PO | 22.35 | 22.09 | 22.40 | 23.45 | 23.88 |  |  |  |  |  |  |  |  |
| Vehicle IP | 21.81 | 21.81 | 22.18 | 22.73 | 23.40 | 22.50 |  |  |  |  |  |  |  |
| Ivermectin IP | 22.14 | 21.49 | 22.05 | 23.39 | 23.20 |  |  |  |  |  |  |  |  |
| Vehicle IP | 22.05 | 22.39 | 22.63 | 22.79 | 25.95 | 26.80 |  |  |  |  |  |  |  |
| Cyclophosphamide IP | 22.25 | 20.63 | 19.84 | 20.41 | 20.48 | 20.26 | 20.21 | 20.94 | 21.25 | 22.38 | 22.99 | 24.03 | 23.03 |
| **Group mean body weight SEM** |  |  |  |  |  |  |  |  |  |  |  |  |  |
| Drug/route | 7 | 10 | 12 | 14 | 17 | 19 | 21 | 24 | 26 | 28 | 31 | 33 | 35 |
| Vehicle PO | 0.50 | 0.45 | 0.45 | 0.44 | 0.60 | 0.00 |  |  |  |  |  |  |  |
| Ivermectin PO | 0.85 | 0.84 | 0.80 | 0.85 | 0.54 |  |  |  |  |  |  |  |  |
| Vehicle IP | 0.71 | 0.82 | 0.84 | 0.89 | 1.69 | 0.00 |  |  |  |  |  |  |  |
| Ivermectin IP | 0.59 | 0.49 | 0.68 | 0.77 | 1.01 |  |  |  |  |  |  |  |  |
| Vehicle IP | 0.90 | 0.74 | 0.75 | 1.09 | 0.90 | 0.00 |  |  |  |  |  |  |  |
| Cyclophosphamide IP | 0.67 | 0.69 | 0.76 | 0.69 | 0.70 | 0.65 | 0.63 | 0.57 | 0.63 | 0.65 | 0.59 | 0.55 | 0.85 |

## BTB Study AAZ-1268-0-8B

| **Group Mean Body Weight (g)** |  |  |  |  |  |  |  |  |  |  |  |
|  | **Study Day** |  |  |  |  |  |  |  |  |  |  |
| Drug/dose/route | 0 | 2 | 4 | 7 | 9 | 11 | 15 | 18 | 22 | 25 | 29 |
|---|---|---|---|---|---|---|---|---|---|---|---|
| Vehicle IP | 20.29 | 20.87 | 21.42 | 21.62 | 22.01 | 21.44 | 22.36 | 23.36 | 23.81 | 24.57 | 23.85 |
| Ivermectin 10 mg/kg IP | 21.13 | 20.78 | 21.25 | 22.00 | 22.14 | 22.19 | 22.33 | 23.22 | 24.02 | 24.40 | 25.07 |
| Ivermectin 7.5 mg/kg IP | 21.36 | 20.29 | 22.61 | 21.25 | 22.29 | 21.82 | 22.50 | 23.04 | 23.73 | 24.61 | 24.93 |
| Ivermectin 5 mg/kg IP | 21.51 | 21.22 | 22.31 | 22.63 | 23.24 | 22.55 | 23.58 | 23.84 | 24.43 | 24.77 | 24.94 |
| Vehicle PO | 19.81 | 19.82 | 20.74 | 20.89 | 21.62 | 20.85 | 22.00 | 22.39 | 22.90 | 23.35 | 23.19 |
| Ivermectin 10 mg/kg PO | 19.39 | 19.65 | 19.99 | 20.29 | 20.85 | 20.82 | 21.50 | 21.77 | 22.21 | 22.07 | 22.22 |
| Ivermectin 7.5 mg/kg PO | 20.48 | 20.38 | 21.45 | 21.69 | 22.14 | 21.90 | 23.06 | 23.65 | 24.56 | 24.44 | 24.69 |
| Ivermectin 5 mg/kg PO | 20.92 | 20.48 | 21.68 | 22.19 | 22.52 | 22.35 | 23.36 | 24.09 | 24.45 | 25.41 | 25.35 |
| **Group mean body weight SEM** |  |  |  |  |  |  |  |  |  |  |  |
| Drug/dose/route | 0 | 2 | 4 | 7 | 9 | 11 | 15 | 18 | 22 | 25 | 29 |
| Vehicle IP | 0.19 | 0.22 | 0.38 | 0.69 | 0.43 | 0.53 | 0.42 | 0.81 | 0.59 | 0.46 | 0.82 |
| Ivermectin 10 mg/kg IP | 0.40 | 0.26 | 0.82 | 0.27 | 0.17 | 0.36 | 0.45 | 0.04 | 0.51 | 0.48 | 0.61 |
| Ivermectin 7.5 mg/kg IP | 1.16 | 1.08 | 0.90 | 0.77 | 0.67 | 0.58 | 0.85 | 1.07 | 0.88 | 1.37 | 1.30 |
| Ivermectin 5 mg/kg IP | 0.33 | 0.53 | 0.69 | 0.43 | 0.42 | 0.53 | 0.97 | 0.63 | 0.62 | 0.73 | 0.63 |
| Vehicle PO | 0.63 | 0.69 | 0.74 | 0.64 | 0.54 | 0.78 | 0.55 | 0.61 | 0.49 | 0.43 | 1.34 |
| Ivermectin 10 mg/kg PO | 0.42 | 0.20 | 0.03 | 0.36 | 0.24 | 0.47 | 0.12 | 0.20 | 0.30 | 0.04 | 0.04 |
| Ivermectin 7.5 mg/kg PO | 1.07 | 1.21 | 0.68 | 1.10 | 1.06 | 1.09 | 1.35 | 1.18 | 1.31 | 1.48 | 1.17 |
| Ivermectin 5 mg/kg PO | 0.19 | 0.35 | 0.46 | 0.43 | 0.66 | 0.47 | 0.52 | 0.41 | 0.38 | 0.75 | 0.71 |

